# NAD^+^ metabolism confers targetable vulnerability to Hodgkin lymphoma

**DOI:** 10.64898/2026.12.22.775982

**Authors:** Wiebke Beninga, Lea Marie Jeude, Frederike von Bonin, Martina Vockerodt, Philipp Stegen, Ruth Leben, Stefanie Schwarz, Andrea Nubbemeyer, Margarete Laage, Leander K. May, Irene Gomez Garcia, Nicole Schmidt, Sarah Garbode, Denis Moll, Gonzalo G. Rodriguez, Christian Dullin, Carolin Wichmann, Raphael Koch, Stefan Glöggler, Raluca Niesner, Jörg Wilting, Dieter Kube

**Affiliations:** Clinic for Hematology and Medical Oncology, University Medical Center Göttingen, Robert-Koch-Str. 40, 37075 Göttingen, Germany; Department of Anatomy and Cell Biology, University Medical Center Göttingen, Kreuzbergring 36, 37075 Göttingen, Germany; Biophysical Analytics, Deutsches Rheuma-Forschungszentrum (DRFZ), 10117 Berlin, Germany; Dynamic and Functional in vivo Imaging, Freie Universität Berlin, 14163 Berlin, Germany; Clinical and Interventional Radiology, University Medical Center Göttingen, Robert-Koch-Str. 40, 37075 Göttingen, Germany; NMR Signal Enhancement Group, Max Planck Institute for Multidisciplinary Sciences, Am Fassberg 11, 37077 Göttingen, Germany; Center for Biostructural Imaging of Neurodegeneration (BIN) of the University Medical Center Göttingen, Von-Siebold-Str. 3a, 37075 Göttingen, Germany; Molecular Architecture of Synapses Group, Institute for Auditory Neuroscience and InnerEarLab, University Medical Center Göttingen, von Siebold Str. 3a, 37075 Göttingen Göttingen, Germany

**Keywords:** Hodgkin lymphoma/ NAMPT, NAMPT inhibitors FK866 and OT-82, metabolom, FLIM, PHIP, SCENITH, preclinical xenograft model/

## Abstract

Classical Hodgkin’s lymphoma (cHL) is one of the most common lymphomas in the Western world with particular poor prognosis after multiple relapses. cHL is characterized by low numbers of lymphoma cells which is why functional and mechanistic studies on new targeted therapies are limited. We propose that nicotinamide adenine dinucleotide (NAD^+^) metabolism and especially nicotinamide phosphoribosyltransferase (NAMPT) may be an Achilles’ heel in cHL. Indeed, distinct NAMPT-specific inhibitors induced dose-dependent cytotoxicity in cHL cells, which was rescued by Nicotinamide mononucleotide, proving their on-target activity. A variety of analyses of living cells have facilitated the identification of novel mechanisms through which NAMPT inhibitors exert their effects. Inhibition of NAMPT results in a series of severe, widespread metabolic changes that affect the metabolic plasticity of cHL cells. NAMPT inhibition impaired enzymatic activities, reduced OxPhos capacity, glycolytic reserve, and promoted mitochondrial pyknosis-induced necrosis and reduced tumor burden. In normal B cells new regulatory circuits for NAMPT were identified, which could be involved in adverse NAMPT inhibition effects. Together, our findings demonstrate that NAD^+^ metabolism is crucial for cHL cell survival and involved B cell activation.

## Novelty and Impact

We provide new insights into cHL and B cell metabolism and provide an improved preclinical model for cHL for fast drug screening. We demonstrate that cell metabolism in cHL cells is flexible, with both active glycolysis and OxPhos, relying on the supply of NAD^+^. Thus, novel mechanisms are provided through which NAMPT inhibitors exert their effects. It is demonstrated that NAD(H)-dependent enzymatic reactions represent a promising group of therapeutic targets in cHL.

A profound reprogramming of the metabolism of tumor cells is a hallmark of cancer biology ^1^. Classical Hodgkin’s lymphoma (cHL), is one of the most frequent lymphomas in the Western world ^2^. It is characterized by low numbers of lymphoma cells, called Hodgkin and Reed-Sternberg cells, which constitute only 1 % of the lymphoma tissue, making tumor cell-specific analysis of reprogrammed cell metabolism difficult in the *in vivo* setting. Therefore, current studies are limited to descriptive analyses of cell lines, immunohistochemical analyses of metabolic enzymes in primary tumor tissues, and single-cell transcriptomic profiling ^3–7^. Nevertheless, these studies suggest an aberrant cHL cell metabolism due to the altered expression of metabolic enzymes. Moreover, conflicting data on cell metabolism of cHL cells call for further analysis ^3,5,6^. Initial analyses revealed that glutaminolysis and oxidative phosphorylation (OxPhos) are crucial for cHL cells while the impact of glycolysis (Warburg effect) has remained controversial ^3,5,6^.

Despite substantial progress in cHL treatment, the poor prognosis of patients with either refractory or relapsed disease as well as severe side effects of current chemotherapies remain a significant challenge ^2,8^. Although immunomodulatory drugs and antibody-drug conjugates have been introduced into cHL therapy, potentially improving outcome and mitigating short- and long-term side effects ^2^. Therefore, there is still a strong need for alternative or supplemental treatment strategies for patients with cHL with relapse ^8–13^. A better understanding of the specific cHL cell metabolism and its targetable vulnerabilities could also further enhance the benefits of PET/CT for diagnosing and monitoring the treatment of cHL patients and/or immune checkpoint therapies ^14–16^. In particular, the important classification of cHL patients into risk groups using PET/CT scans highlights the need for a better understanding of the underlying metabolic processes ^17^.

There is growing evidence that nicotinamide adenine dinucleotide (NAD^+^) metabolism, and in particular nicotinamide phosphoribosyltransferase (NAMPT), are upregulated in tumor cells and are essential for their survival, growth and proliferation ^7,18–23^. NAD^+^/NADH functions as cofactor involved in numerous cellular redox-reactions ^24,25^. NAD^+^ also serves as the precursor for nicotinamide dinucleotide phosphate (NADP^+^), which is crucial in several metabolic pathways and absolutely essential for life,^25^. Consequently, NAD^+^ limitation seriously affects metabolic efficacy. Currently, four partially redundant NAD^+^ synthesis pathways are known (schematic presentation in **FIGURE 1B**),^25^. The majority of the daily requirement for NAD^+^ is synthesized through the salvage pathway. In this pathway, nicotinamide is first converted into nicotinamide mononucleotide (NMN) by NAMPT. NMN is then converted into NAD^+^ by nicotinamide mononucleotide adenylyltransferase (NMNAT).

**FIGURE 1:**
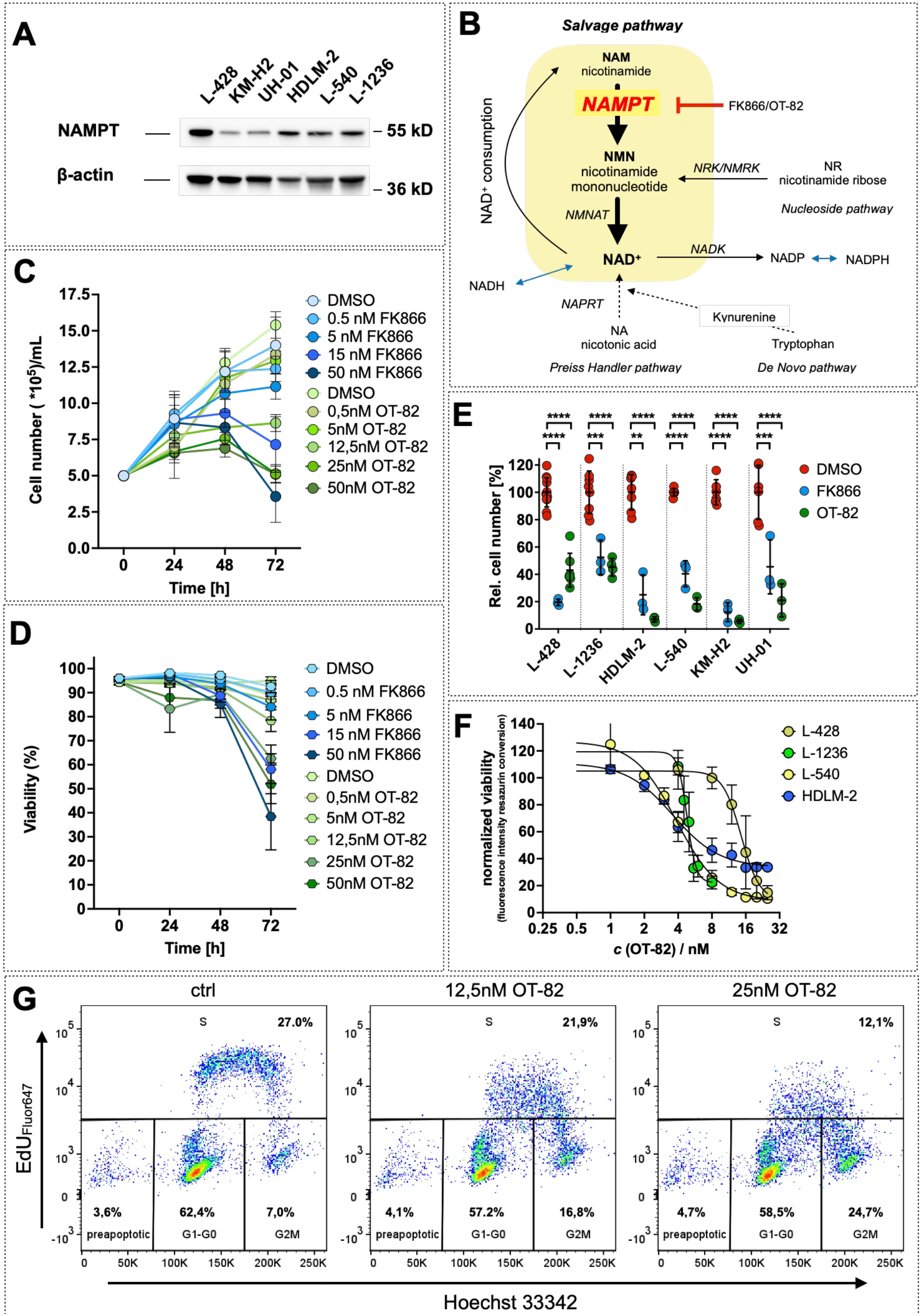
Inhibition of NAMPT is cytotoxic for cHL cells in a time and dose dependent manner. **(A)** Western blot analysis of NAMPT in the cHL cell lines L-428, KM-H2, UH-01, HDLM-2, L-540 and L-1236 shows heterogeneous NAMPT protein levels. **(B)** Schematic presentation of the NAD^+^ synthesis pathways with the focus on NAMPT (NADK -NAD Kinase; NAMPT -Nicotinamide Phosphoribosyltransferase; NMNAT -Nicotinamide Nucleotide Adenylyltransferase; NAPRT -Nicotinate Phosphoribosyltransferase; NRK/NMRK - Nicotinamide Riboside Kinase). **(C/D)** Cultivation of L-428 cHL cells over 3 days in the presence of different concentrations of NAMPT inhibitors FK-866 or OT-82 demonstrating a time- and concentration-dependent cytotoxicity as revealed by Neubauer chamber cell counting (C) and trypan-blue cell viability measurement (D). **(E)** Cultivation of cHL cell lines in the presence of FK866 (50 nM) or OT-82 (25 nM) for 72 h leads to significant reduction of cell numbers indicating a toxic effect of NAMPT inhibition. Values are shown as relative cell numbers compared to the DMSO control in percent (mean ± s.d.). **(F)** Cultivation of cHL cell lines in the presence of different concentrations of OT-82 for 72 h using a metabolic assay (resazurin conversion) was used to define IC50 values as presented in **Suppl. Table 1**. **(G)** Dose dependent changes in cell cycle phases of L-540 cells analysed by flow cytometry using EdU labeling and Hoechst33342 staining. Inhibiting NAMPT changes the phases of the cell cycle by increasing the G2/M phase, which supports the idea of G2/M cell cycle arrest and disruption of the S phase. No changes in pre-apoptotic cell numbers can be detected. Shown is a representative analysis from three independent experiments. See also **Suppl.** FIGURE 2D.

The metabolic dependencies of cHL cells, particularly their reliance on NAD⁺ metabolism, remain poorly understood, and their potential as therapeutic vulnerabilities has not been investigated. A systematic analysis of the NAD^+^ metabolism with particular emphasis on the mode of action of NAMPT inhibitors and a comparison with B cell lines and activated primary human B cells is still missing ^26^.

Here, we provide preclinical evidence that NAMPT is the pivotal enzyme in the NAD^+^ metabolism of cHL cells, and is sensitive to inhibition. Treatment with NAMPT inhibitors induces mitochondrial pyknosis-induced necrosis, and reduces tumor burden in a preclinical xenograft model. We present new mechanistic insight into the consequences of NAMPT inhibition in living cells and characterize the accompanying severe metabolic alterations. We demonstrate that glycolysis and OxPhos are both active in cHL cells, albeit with limited plasticity and dependent on NAD^+^ supply. In primary human B cells we characterized new regulatory circuits for NAD(H) elevation. Our findings highlight the importance of NAD^+^ metabolism for B cell activation and its crucial role in cHL cell survival.

## Material and Methods

### Cell lines and reagents

L-540 (RRID:CVCL_1362), KM-H2 (RRID:CVCL_1330), HDLM-2 (RRID:CVCL_0009), and HEK293T (RRID:CVCL_0063) cells were obtained from the DSMZ (Braunschweig, Germany). L428 (RRID:CVCL_1361) and L1236 (RRID:CVCL_2096) cells were obtained from Prof. Volker Diehl (Cologne, Germany). P493-6 (RRID:CVCL_6783) cells were a kind gift of Georg Bornkamm (Munich, Germany). UHO1 (RRID:CVCL_2220) cells were gifted by R. Küppers (Essen, Germany) and HT-29 (RRID:CVCL_0320) were kindly provided by H. Bastians (Göttingen, Germany). All cell lines were identified and screened for cross contamination by STR profiling conducted by the DSMZ (Braunschweig, Germany). Regular monitoring of Mycoplasma contamination was performed by PCR using the Venor-GeM Mycoplasma Detection Kit (Sigma-Aldrich, Munich, Germany). Additional reagents, stimulants and antibodies are summarized in **Suppl. Table 2-4.**

### Metabolism analysis

Analysis of respiration and extracellular acidification, label-free NAD(P)H-fluorescence lifetime measurement (FLIM), ParaHydrogen Induced Polarization (PHIP) NMR, SCENITH (single-cell energetic metabolism by profiling translation inhibition), the determination of the intracellular NAD(H)/NADP(H) levels by bioluminescent measurement and label-free, live-cell analysis for Metabolic profiling by exploiting NAD(P)H and FAD fluorescence via flow cytometry to define the optical redox ratio are described in detail within the supplementary material and methods section.

### In ovo xenograft assay of human cHLs - chick chorioallantoic membrane (CAM) assay

The *in ovo* assay was performed as described recently ^27^. Briefly cells embedded in Matrigel (BD Bioscience, Franklin Lakes, USA) in the presence or absence of FK866 or OT-82, were inoculated onto the CAM of embryonic day 10. Tumors were harvested after 4 days and tumor areas were analyzed with the light microscopy photos and ImageJ software 1.45s (National Institutes of Health, Bethesda, USA). In addition, the tumor volume was defined by µCT scans after specimens were stained with phosphotungstic acid. Further details can be found in supplementary material and methods.

## Results

### Inhibition of NAMPT in cHL cells depletes NAD^+^/NADH and is cytotoxic

To gain insight into the NAD^+^ metabolism of cHL cells, the protein amount of NAMPT was investigated in different cHL-derived cell lines. A heterogeneous amount of NAMPT was observed, with L-428 exhibiting the highest and KM-H2 and UH-01 the lowest while HDLM-2, L-540, and L-1236 had intermediate NAMPT amounts (**FIGURE 1A**).

The impact of NAMPT inhibition in cHL cells, the cytotoxic activity of the NAMPT inhibitors of the first generation (FK866 (APO866, Daporinad)) and an alternative inhibitor (OT-82) was tested. An EC_50_ of 14.5nM for FK866 was recently published for L-428 cells and was used for reference. ^22^. A dose and time dependent reduction of cell numbers and their viability was found not only for FK-866 but also for OT-82 in L-428 cells (**FIGURE 1C, D**)(**Suppl. Table 1**). A significant reduction of cell numbers was also observed for L-1236, L-540, KM-H2, HDLM-2 and U-H01 (**FIGURE 1E**). The EC₅₀ values were in the range of 3 -23nM (**FIGURE 1F**)(**Suppl. Table 1**). Cell numbers and NAMPT protein amounts remained unaffected after 24h (**Suppl. FIGURE 1).** Other NAMPT inhibitors, including GNE-618 (100nM), KPT-9274 (1µM) and NAMPT-IN-1 (100nM), induced comparable effects as FK866/OT-82 on cell number and viability after 72h, supporting the specificity of the observed inhibitor cytotoxicity (**Suppl. FIGURE 2A, B**).

NAMPT inhibition was associated with different degrees of G2/M cell cycle arrest in cHL cell lines with no changes in pre-apoptotic cell amounts (**Suppl. FIGURE 2C**). A dose dependent disruption of the S-Phase and therefore replication by OT-82 mediated NAMPT inhibition was observed by a more detailed analysis (**FIGURE 1G, Suppl. FIGURE 2D**). The increase in the G2/M-cell cycle phase was further supported by this analysis. Again, no changes in pre-apoptotic cell numbers were detected.

To test whether the NAMPT inhibitors specifically target the NAD^+^ salvage pathway we performed rescue experiments with NMN. In all four tested cHL cell lines, the simultaneous application of 100µM NMN with the inhibitors FK866 or OT-82 resulted in a potent rescue of the cell numbers (**FIGURE 2A**).

**FIGURE 2:**
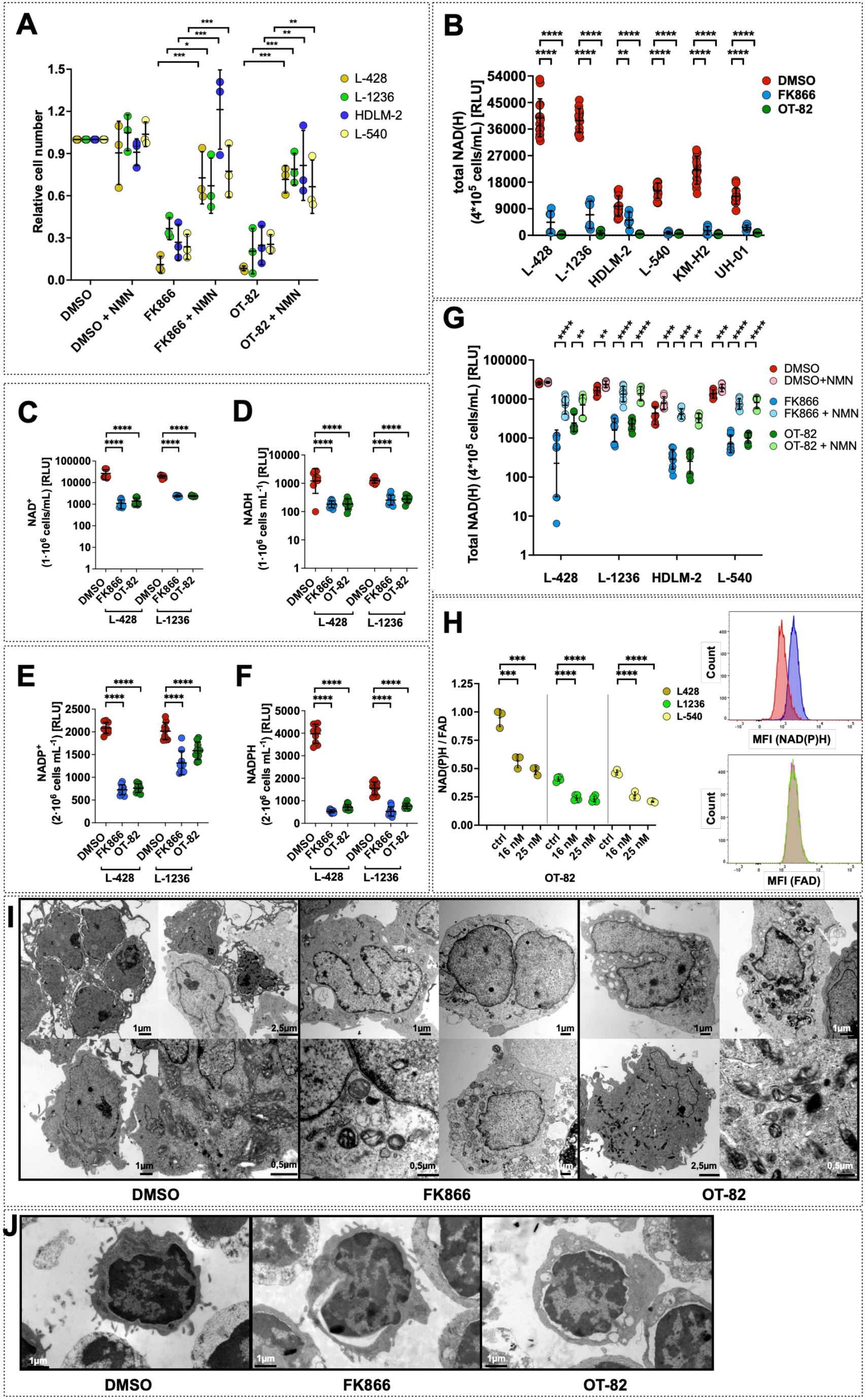
Inhibition of NAMPT in cHL cells is toxic, depletes NAD(P)^+^/NAD(P)H, can be rescued with NMN and induces specific morphological changes. (A) Measurements of cell numbers of cHL cells L-428, L-540, L-1236 and HDLM-2 treated with 50 nM FK866 or 25 nM OT-82 in the absence or presence of 100 µM NMN demonstrate the capacity of NMN to rescue the specific inhibition of NAMPT (n=3, mean ± s.d). (B) Significant reduction in total NAD(H) after 48 h NAMPT inhibitor treatment as in Figure 1E. Values are presented as relative luminescence units (RLU) related to the cell number (n=3, mean ± s.d). **(C-F)** Depletion of NAD^+^ (C), NADH (D), NADP^+^ (E) and NADPH (F) in L-428 and L-1236 cells after treatment with 50 nM FK866 or 25 nM OT-82 for 48 h. Values are presented as relative Luminescence units (RLU) related to the cell number (n=3, mean ± s.d). **(G)** Measurement of total NAD(H) of the cHL cells L-428, L-540, L-1236 and HDLM-2 treated with 50 nM FK866 or 25 nM OT-82 in the absence or presence of 100 µM NMN demonstrate the capacity of NMN to rescue the specific NAMPT inhibition (n=3, mean ± s.d). **(H)** The redox ratio of NAD(P)H/FAD is changed by treating cHL cells with NAMPT inhibitor OT-82 in a dose-dependent manner. NAD(P)H and FAD were measured by flow cytometry in a label-free approach. Cells were incubated with OT-82 for 24 h (n=3, mean ± s.d). Shown are representative histograms of median fluorescence intensitiy (MFI) for L-428 cells for NAD(P)H ctrl (blue), OT-82 treated (red) and for FAD ctrl (green) and OT-82 treatment (pink). One-way ANOVA and Tukey’s multiple comparison test: significance levels are shown compared with DMSO controls, * p < 0.05, ** p < 0.01, *** p < 0.001, **** p < 0.0001. RLU = relative luminescence units. **(I)** NAMPT inhibition is associated with dramatic morphological changes leading to cell death by necrosis, but does not alter intrinsic apoptotic pathways nor autophagy or necroptosis. Transmission electron microscopy (TEM) of L-1236 cells with or without NAMPT inhibition for 48 h reveals morphological changes (see text). L-1236 were cultured in DMSO, 50 nM FK866 or 25 nM OT-82. Note the morphological changes of cHL cells and especially the shrinkage and condensation (pyknosis) of mitochondria after NAMPT inhibition. Corresponding TEM pictures for L-428 cells are shown in **SUPPLEMENTAL FIGURE 3A-C**. **(J)** TEM of primary human B cells in the presence or absence of 50 nM FK866 or 25 nM OT-82 for 48 h. FK866 or OT-82 treatment induces perinuclear edema. Signs for mitochondrial pyknosis as in cHL cells were not noted. Bar = 1 µm

Next, we investigated the impact of NAMPT inhibition on the total NAD(H) levels in cHL cells. Treatment of cells with either FK866 or OT-82 resulted in a significant decrease of total NAD(H) (**FIGURE 2B**). In line with this, a significant reduction in NAD(P)^+^ and NAD(P)H was observed (**FIGURE 2 C-F**). The decrease of NAD(H) was time- and concentration-dependent as shown for OT-82 (**Suppl. FIGURE 2E, F**). This finding corroborates recent data on FK866 ^20^. The simultaneous application of 100µM NMN alongside the inhibitors resulted in potent cell rescue and a significant restoration of total NAD(H) levels underscoring the high specificity of NAMPT inhibition (**FIGURE 2A, G**).

Changes in the redox state were measured with or without NAMPT inhibition by flow cytometric label-free measurements of NAD(P)H and FAD ^28,29^. The ratio of NAD(P)H/FAD was reduced in a dose dependent manner indicating a redox shift by NAMPT inhibition (**FIGURE 2H**).

In summary, the specific inhibition of the rate-limiting enzyme in the NAD^+^ salvage pathway leads to a decrease in NAD(P)^+^/NAD(P)H, which affects the cell cycle and NAD(P)H/FAD ratio. Both cytotoxicity and NAD(H) reduction can be significantly rescued by NMN, which highlights the specificity of the intervention.

### Inhibition of NAMPT is associated with morphological changes toward a necrotic phenotype in cHL cells initiated by mitochondrial shrinkage and condensation (pyknosis).

To better understand the impact of specifically inhibiting the rate-limiting enzyme in the NAD^+^ salvage pathway, we analyzed changes in cHL cell morphology using transmission electron microscopy (TEM). NAMPT inhibition induced a distinct sequence of morphological alterations, highly evident after 48h (**FIGURE 2I, Suppl. FIGURE 3A, B, C**). These alterations encompassed the reduction of mitochondrial size and the condensation of the mitochondrial matrix. Additionally, cytoplasmic vacuolization, swelling of the entire cell including the nucleus, loss of heterochromatin, loss of cell organelles, and the disruption of the cell membrane resulting in the release of cytoplasm could be observed. cHL cells showed nuclear membrane dilatation, circumscribed chromatin condensation and increased cell volume. No multinucleation, which is indicative of mitotic catastrophe or chromatin condensation and no autophagosomes were observed (**FIGURE 2I; Suppl. FIGURE 3A, B, C**) ^30,31^. Plasma membrane blebbing as a morphological feature of apoptosis was absent. The morphological changes in NAMPT inhibitor-treated cHL cells indicated a specific form of necrosis, most likely initiated by mitochondrial shrinkage and condensation (pyknosis), which we designated <u>mi</u>tochondrial <u>p</u>yknosis-<u>i</u>nduced <u>n</u>ecrosis (MiPiN) (**Figure 2I**, **Suppl. FIGURES 3, 4**).

In addition, the ultrastructure of resting primary human B cells from three donors was investigated with TEM (**FIGURE 2J)**. B cells were enriched by MACS. Purified B cells were cultured in the presence or absence of NAMPT inhibitors for 48h. Treatment of the cells with FK866 or OT-82 induced changes partly similar to those in cHL cells. The number of cytoplasmic protrusions was greatly reduced. In contrast to cHL cells, a distinct perinuclear oedema appeared, indicative of an osmotic imbalance. Mitochondrial shrinkage and condensation were much less pronounced or even absent (**FIGURE 2J, left side)**.

As it was reported that incubation with NAMPT inhibitors can induce autophagy or late apoptosis, we performed additional analyses of cell death programs ^19,22,32^. First mitochondrial apoptosis in relation to NAMPT inhibition was studied by cytochrome c release. Cytochrome c release was analyzed by flow cytometry, as recently described ^33^. Cells were incubated with NAMPT inhibitors 24h prior to the analysis of cytochrome c release. In parallel, we performed a library screen of synthetic peptides to determine the functional relevance of BCL2 family members in the mitochondrial apoptosis machinery in relation to NAD^+^ metabolism. We monitored peptide-mediated cytochrome c release using BH3-profiling with BIM, BAD, HRK, FS1, and MS1. We observed no effect of NAMPT inhibition by FK866 or OT-82 on non-peptide-induced or peptide-mediated cytochrome c release (**Suppl. FIGURE 5A**). This shows that NAMPT inhibition does not affect mitochondrial apoptosis pathways. This result is similar to our TEM observations and the absence of pre-apoptotic cells in cell cycle analysis. As previously established, cHL cells possess a basal autophagic capacity ^34^. However, NAMPT inhibition was insufficient to disrupt this basal autophagy or increase it (**Suppl. FIGURE 5B**). Similarly, phosphorylation of Mixed Lineage Kinase Domain Like Pseudokinase (MLKL) was absent, excluding necroptosis in all tested cell lines (**Suppl. FIGURE 5C**).

Overall, NAMPT inhibition results in partially overlapping morphological changes in cHL cells and primary human B cells, though the severity varies. In cHL cells, the dominant effect is mitochondrial pyknosis-induced necrosis, while in primary B cells, the dominant effect is intracellular edema.

### Inhibition of NAMPT is associated with severe metabolic alterations in cHL cells

Next, to comprehensively characterize the metabolic consequences of NAMPT inhibition, we investigated the metabolism in living cells and evaluated the ratios of enzyme-bound-to-total NAD(P)H at a single-cell level, enzyme-specific activity in real time as well as changes in mitochondrial respiration (OxPhos) and glycolysis (Warburg effect).

First, using two-photon excited NAD(P)H-fluorescence lifetime imaging (FLIM) a systematic mapping of cellular metabolism was performed. This provides information on the relative utilization of glycolysis and OxPhos as well as the overall NAD(P)H-dependent metabolic activity in living cells even at the single-cell level ^35–38^.

L-428 and L-1236 cHL cells were either maintained in medium containing the solvent DMSO or treated with FK866 or OT-82 for 24h before imaging. We observed an increase in NAD(P)H fluorescence lifetime in cells treated with NAMPT inhibitors (**FIGURE 3A-D; Suppl. FIGURE 6A-C**). Phase vector analysis of NAD(P)H FLIM data revealed increased overall metabolic activity upon NAMPT inhibition in both cell lines. This indicates an increased amount of enzyme-bound NAD(P)H, presumably due to a reduced pool of available NAD(P)H (**FIGURE 3A, C and B, D left dot plot**). More NAD(P)H was proportionally bound to metabolic enzymes, presumably to sustain life processes such as energy production. The high fraction of enzymatic activity in the PDH-like lifetime group revealed active glucose/pyruvate-associated mitochondrial metabolism, which was significantly reduced upon NAMPT inhibition **(FIGURE 3D/F)**. Thus, the reduced amount of available NAD(P)H after NAMPT inhibition affects the mitochondrial capacity. We further found that NADPH oxidases (NOX) activity in untreated cHL cells was detectable (**FIGURE 3B, D**), which is in line with basal autophagy in the cHL cell lines ^3,35^. After NAMPT inhibition NOX activity was further increased in both cell lines, which indicates increased oxidative stress. Very low levels of enzymatic activity were detected in the LDH-like lifetime group, independent of the cell line or treatment (**FIGURE 3B, D**). Very low fractions of the LDH-like lifetime group were detected, regardless of cell line or treatment (**FIGURE 3B, D**). This could be explained by the higher usage of mitochondrial pathways compared to the LDH-driven cytosolic pathway in L428 and L1236 cells. This would indicate that mitochondrial pathways are dominant. However, this does not exclude the possibility of subordinate LDH activity leading to lactate production, as demonstrated in our recent proof of principle ^39^. Importantly, both PDH-like lifetime group and LDH-like lifetime group activity is different from other lymphoma cells such as RAMOS cells as shown recently ^35^.

**FIGURE 3:**
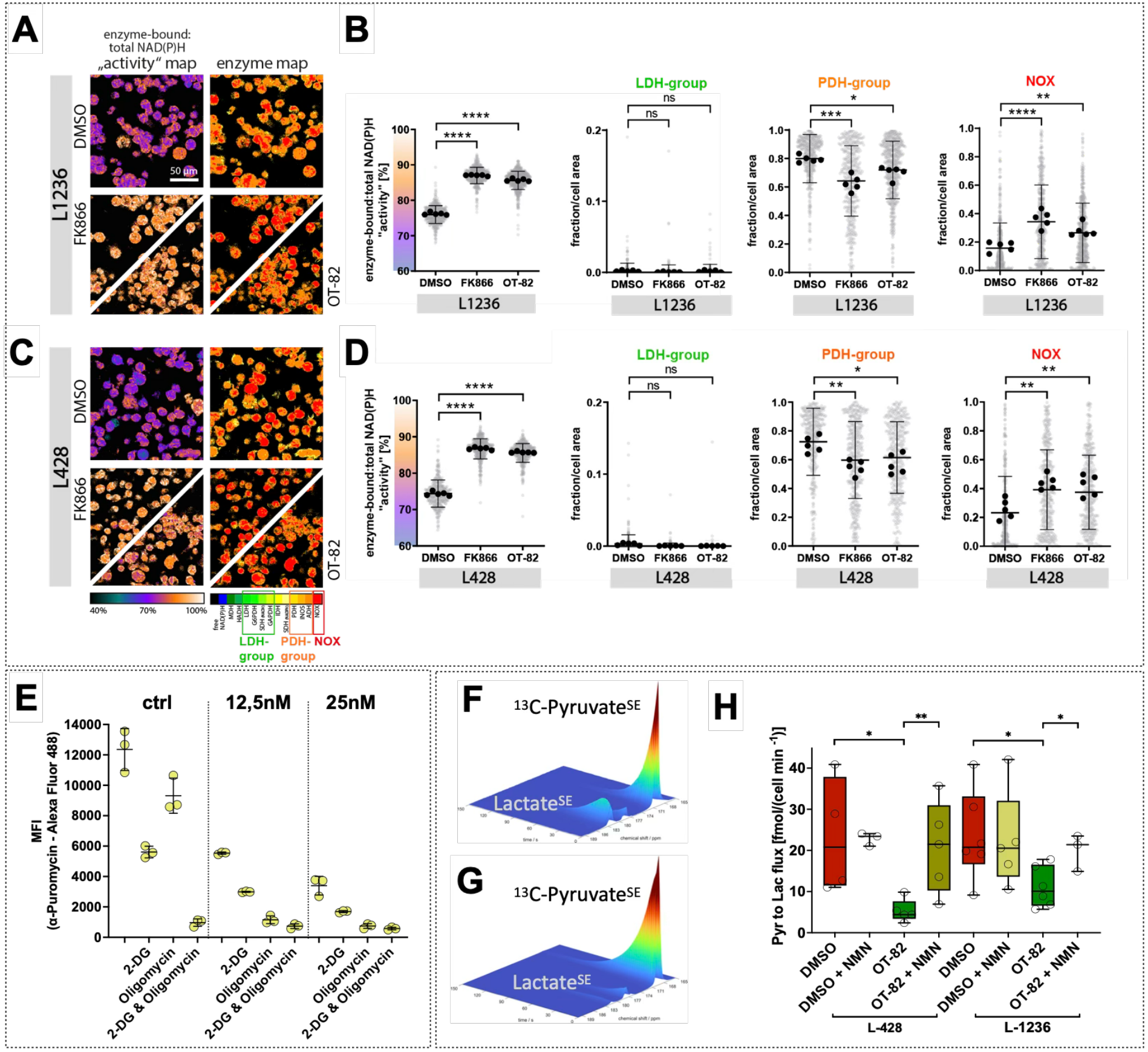
NAMPT inhibition is associated with severe metabolic alterations of cHL cells. (A-D) Severe metabolic alterations by NAMPT inhibition: changes in cHL cell metabolism in living cells as revealed by FLIM. Vector-analysis of NAD(P)H fluorescence lifetime imaging of L-428 and L-1236 HL cells shows profound metabolic changes upon NAMPT inhibition (see also **SUPPLEMENTAL FIGURE 6 A, C)** Representative microscopic image of the enzyme and activity map resulting from vector-analysis of FLIM of cHL cells (**A-B**: L-1236, **C-D**: L-428). Cells were kept in DMSO (upper row) or treated with FK866 (lower row, left) or OT-82 (lower row, right) for 24 h. First column: Metabolic activity maps displaying in each pixel the ratio of enzyme-bound-to-total NAD(P)H in percent; Second column: Maps of allocated enzymes displaying in each pixel the most preferential NAD(P)H-dependent, activated enzyme. Scale bar = 50 µm and applies for all images shown. **(B, D)** Dot plots depicting average overall enzymatic activity, fraction of pixels allocated to enzyme of the LDH-like lifetime group (LDH-group), PDH-like life time group (PDH-group) and NOX per segmented L-1236 (**B**) or L-428 (**D**) cell. Cells kept in DMSO or treated with FK866 or OT-82 (n = 5 fields of view (FoV) / condition, black symbols; approx. 400 cells per treatment, grey symbols). Significance is represented by * p<0.05; ** p<0.01, *** <0.001, **** p<0.0001; p≥ 0.05: ns; one-way ANOVA with Bonferroni’s multiple comparison test. **(E**) Changes in cell metabolism as revealed by SCENTIH analysis. L-540 cells were cultured in corresponding amounts of DMSO or with 12,5/25nM OT-82 for 24h. Cells suspensions were subdivided and left untreated or incubated with 2DG (glycolysis inhibitor) or Oligomycin (OxPhos inhibitor) or both for 1h. Afterwards cells were incubated with puromycin for 1h, permeabilized, fixed and stained with α-puromycin antibodies labelled with Alexa Fluor 488. Fixed cells are than measured by flow cytometry (n=3). **(F,G)** Representative NMR spectra recorded over time showing the formation of lactate from pyruvate in living L-1236 cells as revealed by parahydrogen induced polarization (PHIP) with or without 25nM OT-82 treatment for 24h. **(H)** Flux of pyruvate to lactate in the presence or absence of NAMPT inhibitor OT-82 (25 nM) of L428 and L-1236 cHL cells by PHIP analysis is reduced in NAMPT inhibitor treated cells, but rescued by NMN. Statistical evaluation was performed using one-tailed student’s T test (n ≥ 3).

SCENITH (Single-Cell Energetic Metabolism by Profiling Translation Inhibition) is a method of complex metabolic profiling at the level of individual cells. It can monitor rapid changes in protein translation (ATP usage) ^40^. SCENITH can reveal whether OxPhos, when inhibited by oligomycin, can effectively compensate for energy loss through glycolysis. Conversely, if compensation for glycolysis inhibition by hexokinase inhibitor 2-deoxy-D-glucose (2-DG) occurs through an increase in OxPhos, it would demonstrate metabolic plasticity.

L-540 cells were pretreated with DMSO or OT-82 for 48h, then Puromycin was added and the cells were fixed and permeabilized before being stained with an Alexa-Fluor488-conjugated puromycin antibody (**FIGURE 3E**). L-540 cells treated with 2-DG exhibited a reduced energy supply, while oligomycin’s effect was less pronounced (**FIGURE 3E**, ctrl). Both metabolic pathways were simultaneously inhibited with 2-DG and oligomycin, halting translation due to reduced ATP supply. Thus, the energy supply depends entirely on glycolysis and OxPhos. L-540 cells are glycolytic, but OxPhos can partially compensate, demonstrating metabolic plasticity between glycolysis and OxPhos. NAMPT inhibition decreased the overall translational capacity in a concentration-dependent manner, shifting predominantly to OxPhos dependency (**FIGURE 3E**). An initial depletion of cytosolic NAD(H) pools could explain this, leaving a residual NAD(H) pool in mitochondria, as recent findings suggest (38). The analysis of metabolism during the cell cycle also supports this (**Suppl. FIGURE 6D**). Overall, the level of translational activity in L-540 cells varies throughout the cell cycle, with the highest levels in the S phase and lowest in the G2/M and G1/G0 phases. During translation, both glycolysis and OxPhos are required, with glycolysis being the dominant factor (**Suppl. Figure 6D**, blue (Ctrl)). OT-82 affected metabolic activity during all phases of the cell cycle, shifting the metabolic dependency towards OxPhos in inhibitor-treated cells.

From previous proof-of-principle analyses, we knew that NAMPT inhibitors could reduce lactate dehydrogenase (LDH) activity (pyruvate + NADH to lactate + NAD^+^) in different lymphoma cell lines, and affect the enzyme-bound: total NAD(P)H ratio in lymphoma cells ^35,39^. We extended the real time monitoring of the effects of NAMPT inhibition in living cells by para-hydrogen induced polarization (PHIP) analysis as a measure of lactate generation rate related to related to glycolysis and the Warburg effect. The pyruvate-to-lactate conversion was monitored by recording the ^13^C NMR signals of [1-^13^C]pyruvate and [1-^13^C]lactate (**FIGURE 3F, G, H)**. A flux reduction of pyruvate-to-lactate in both L-428 and L-1236 cells following NAMPT inhibition for 24h was observed, which could be rescued by application of NMN (**FIGURE 3H)** ^35,39^. This flux analysis of pyruvate to lactate conversion and its dependence on NMN (NAD^+^ synthesis from the salvage pathway) further supports our FLIM-based observation of affected enzymatic activities due to NAMPT inhibition. Next we tested by label-free NADH flow cytometry the effects of LDH inhibition with a specific inhibitor (GNE-140). We observed a significant increase in NADH, which is the opposite of the effect observed upon NAMPT inhibition (**Suppl. FIGURE 6E**). Furthermore, unlike OT-82-mediated NAMPT inhibition, LDH inhibition showed an increase in the NADH/FAD ratio (**FIGURE 2H**, **Suppl. FIGURE 6E**).

Next we measured changes in the extracellular acidification rate (ECAR) as a parameter of cancer cell glycolysis. Using the Seahorse Mito Stress Test assay we observed a strong extracellular acidification at the start of the measurements (**Suppl. FIGURE 7A-F**). This acidification was unaffected by NAMPT inhibition in L-428, HDLM-2 and L-1236 cells (**Suppl. FIGURE 7C, E, F**). The treatment of the cells with Oligomycin increased the ECAR. NAMPT inhibition significantly reduced this ECAR increase in L-428, L-540 and L-1236 cells (**Suppl. FIGURE 7B**). Therefore, we propose that NAMPT inhibition over 24h primarily impacts the glycolytic reserve.

To better understand reduced mitochondrial activity after NAMPT inhibition (PDH-like lifetime group), we measured oxygen consumption rates (OCR) using the Seahorse Mito Stress Test assay (**FIGURE 4A**). This assay enables not only the calculation of changes in spare respiratory capacity (SRC) and basal respiration (BR), but also the estimation of ATP production (**FIGURE 4A, Suppl. FIGURE 7G-J)**. In line with our FLIM analysis, NAMPT inhibition for 24h resulted in a significant reduction in OxPhos (**FIGURE 4A**). The ATP production in the presence or absence of NAMPT inhibitors was reduced in all analyzed cell lines. The SRC was significantly reduced in 3/4 cell lines. In contrast, in L-1236 cells ATP production and BR were most strongly affected, but not SRC. We also performed a Seahorse Glyco Stress Test to provide further support for the metabolic changes caused by NAMPT inhibition described above in cHL cells. The cells were initially kept in a medium without glucose. Subsequently, glucose was added to characterize glycolytic activity followed by Oligomycin to determine the glycolytic capacity and reserve of the cells (**FIGURE 4B, Suppl. FIGURE 8A-H**). These analyses clearly showed that cHL cells utilise glucose and convert it into lactate very efficiently. Anaerobic glycolysis increased further after OxPhos was inhibited with Oligomycin. This supports the view that OxPhos inhibition can be compensated by glycolysis (**Suppl. FIGURE 8E-H**). In line with the Mito Stress

**FIGURE 4:**
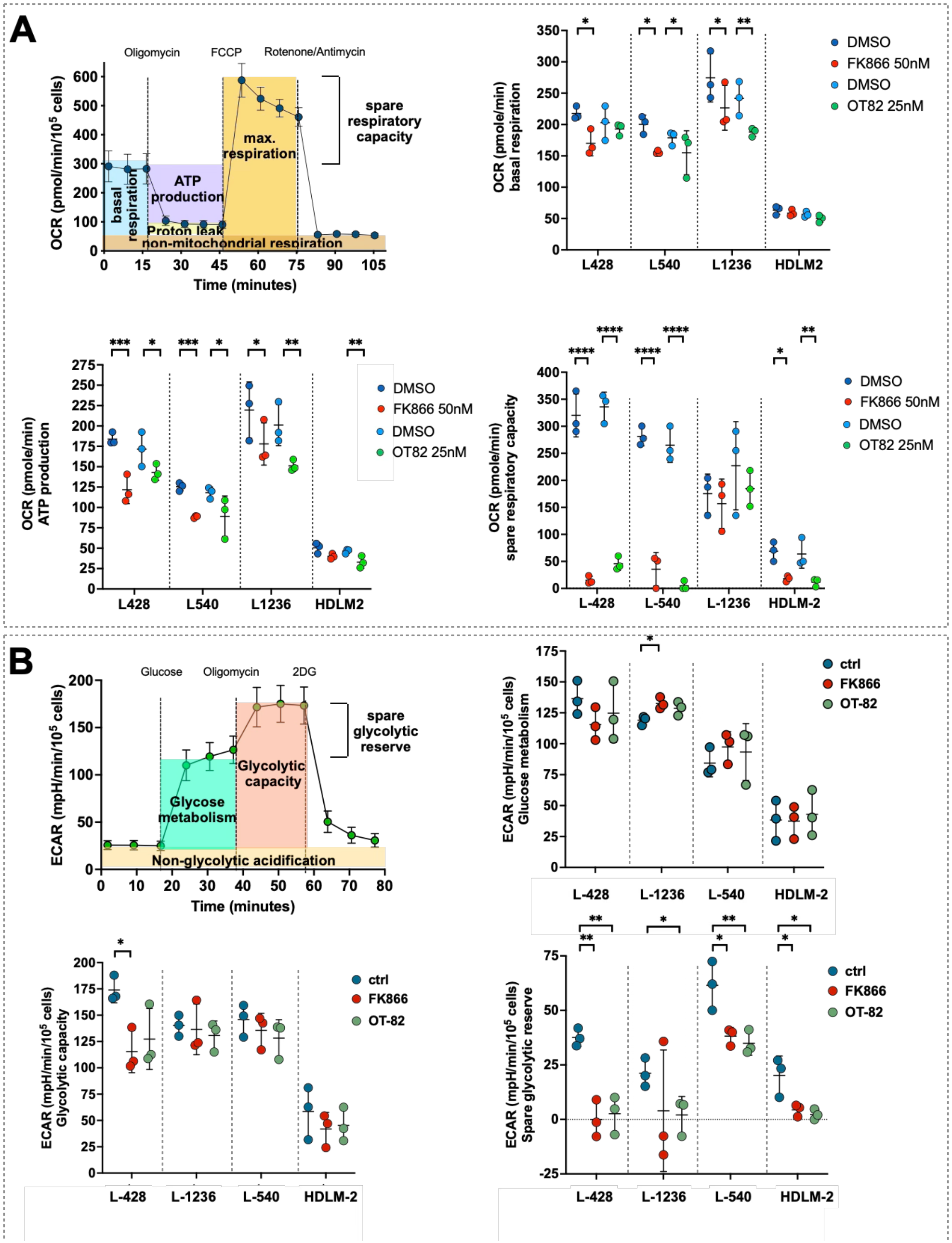
Inhibition of NAMPT is associated with severe changes in the spare respiratory capacity and the spare glycolytic reserve incHL cells. **(A)** Schematic presentation of different parameters which can be calculated from the presented measurements. From these analyses the spare respiratory capacity (SRC), basal respiration (BR) and maximal respiration (MR) can be calculated in addition to estimating the ATP production and non-mitochondrial respiration. The rate determined after the addition of Rotenone/antimycin A was subtracted as background (non-mitochondrial respiration). The spare respiratory capacity (SRC) can be calculated from the basal and maximal respiration. The oxygen consumption rate (OCR) is affected after 24 h NAMPT inhibition in cHL cell lines using the Mito Stress Test assay. Changes in the basal respiration, the spare respiratory capacity and ATP production are shown. Strongest effects were observed for the spare respiratory capacity (n=3). See also **Suppl FIGURE 7** **(B)** Schematic presentation of different parameters which can be calculated from the presented measurements. From these analyses the glucose metabolism, the glycolytic capacity and the spare glycolytic reserve can be calculated. NAMPT inhibition in cHL cell lines for 24h reduces the spare glycolytic reserve, whereas the glucose metabolism and glycolytic capacity are barely affected at this time point as revealed by the Glyco Stress test. Statistical evaluation was performed using one-tailed student’s T test or one-way ANOVA test * p < 0.05; * p < 0.01, *** < 0.001, **** p < 0.0001. See also **Suppl FIGURE 8**.

Test analysis, inhibition of NAMPT affected the glycolytic reserve, which was comparable to the differences in SRC. (**FIGURE 4A, B**). The results point to a scenario in which NAMPT inhibition and the decrease in NAD(H) initially affect the metabolic plasticity of cHL cells. However, once the reserves are exhausted, cell death is inevitable.

In summary, different analyses of living cells have enabled us to identify new mechanisms by which NAMPT inhibitors exert their effects. NAMPT inhibition leads to severe, widespread metabolic changes that affect the metabolic plasticity of cHL cells, strongly impacting mitochondrial function and glycolysis.

### NAD^+^ metabolism in P493-6 B cells and primary human B cells

In the vast majority of cases cHL is derived from B cells. In order to assess potential side effects of NAMPT inhibition, it is important to obtain deeper insight into NAD^+^ metabolism of primary B cells. It has recently been shown that FK866 can induce lymphocyte death ^26^. However, its effects on normal lymphocytes are not well understood. Therefore, we analyzed whether NAMPT expression and NAD⁺ metabolism are upregulated during the activation or transformation of normal human B cells and investigated the effects of NAMPT inhibition.

First, NAMPT expression was investigated in the established B cell line P493-6 which is highly suitable to study various states of differentiation of B cells including resting B cells (P493-6^MYClow^), activated B cells (stimulated P493-6^MYClow^), and *MYC*-transformed B cells (P493-6^MYChigh^) ^41^. Previous studies on P493-6^MYChigh^ cells have shown that the metabolic reprogramming supports cell proliferation ^5,42^. We observed high levels of *NAMPT* mRNA in P493-6^MYChigh^ in comparison to P493-6^MYClow^. Then, the P493-6^MYClow^ cells were stimulated with IL10, CpG, IL10+CpG, IL21, CD40 ligand, or by anti-human IgM F(ab’)2 for 24 h. Mostly, a weak increase of *NAMPT* mRNA was observed, but a highly significant increase after stimulation with IL10+CpG (**FIGURE 5A**) ^5,43^. Similarly, the strongest increase in NAMPT protein amounts was observed after IL10+CpG and anti-human IgM F(ab’)2 stimulation (**FIGURE 5B, Suppl. FIGURE 9A**). In line with this, the analysis of total NAD(H) showed higher levels in P493-6^MYChigh^ cells, and after stimulation of P493-6^MYClow^ cells with IL10+CpG and anti-human IgM F(ab’)2 (**FIGURE 5C**). This increase in total NAD(H) was also accompanied by an overall increase in metabolic activity as revealed by SCENITH (**Figure 5D**). P493-6^MYClow^ cells and P493-6^MYChigh^ cells exhibited different metabolic activity. Stimulation of P493-6^MYClow^ cells with various stimuli resulted in an increase in metabolism less pronounced as compared to P493-6^MYChigh^ cells (**Figure 5D**). Treatment of P493-6^MYChigh^ cells with 2DG resulted in a strong and almost complete reduction in energy supply (**FIGURE 5D**). This was less pronounced after Oligomycin treatment. Inhibition of both metabolic pathways simultaneously (2DG+Oligomycin) in P493-6^MYChigh^ cells did not result in a stronger metabolism reduction than after 2DG treatment alone. This suggests a low metabolic plasticity from glycolysis to OxPhos. Unstimulated and stimulated P493-6^MYClow^ cells treated with 2DG showed a reduced energy supply, which was less affected by Oligomycin but 2DG+Oligomycin led to a complete halt in translation (**FIGURE 5D**). Thus, both glycolysis and OxPhos contribute to the translational capacity of P493-6^MYClow^ cells. The fact that OxPhos can partially compensate for impaired glycolysis suggests stimulus-dependent plasticity between glycolysis and OxPhos. Importantly, the treatment of IL10+CpG-stimulated P493-6^MYClow^ and of P493-6^MYChigh^ cells with 2 nM FK866 or OT-82 significantly reduced cell proliferation, which is in line with recent studies on FK866 responses in P493-6^MYChigh^ cells (**FIGURE 5E**) ^44^.

**FIGURE 5:**
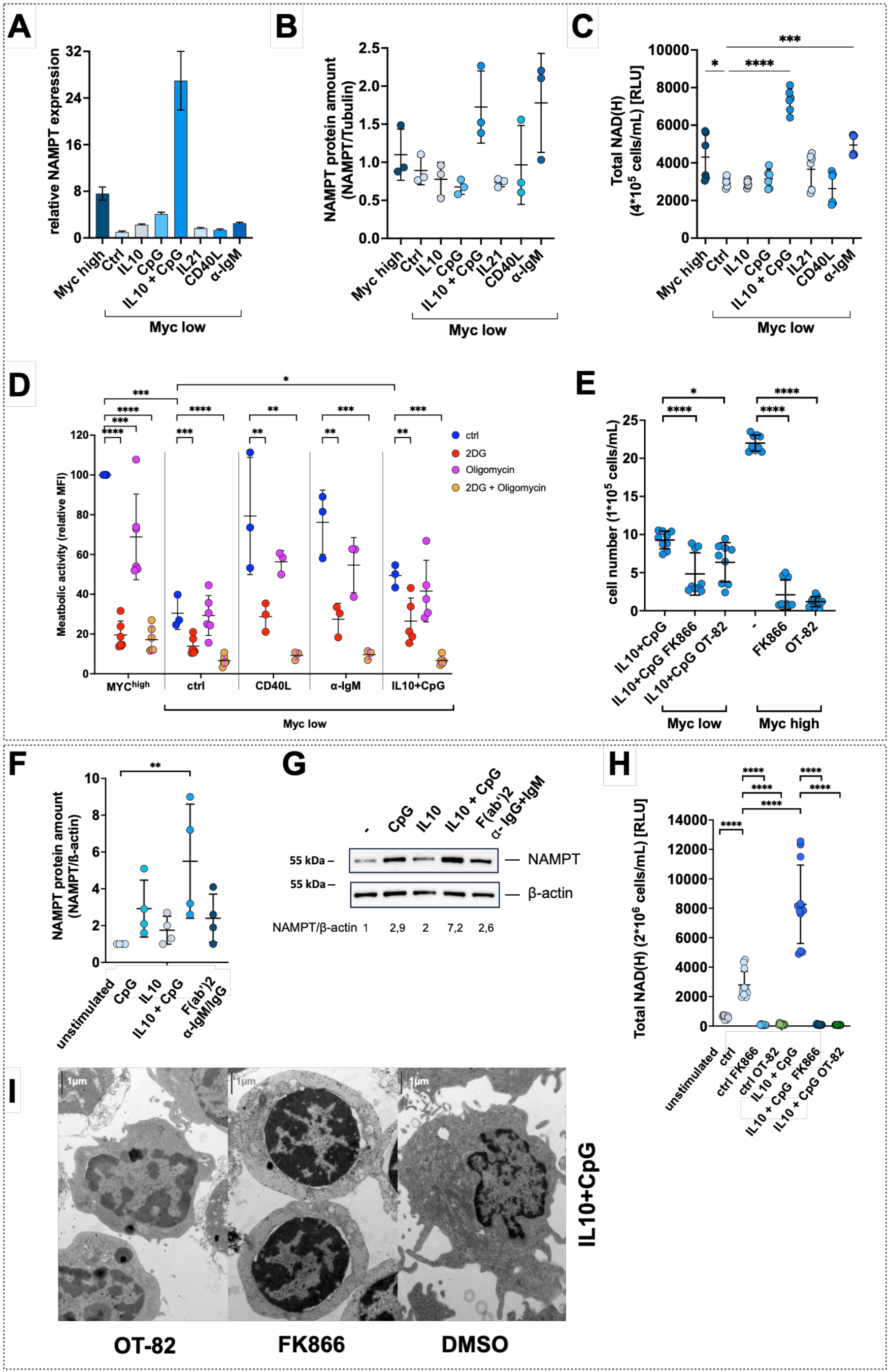
NAMPT expression and NAD^+^ metabolism are activated by different stimuli in P493-6 B cells and in primary human B cells. **(A)** RT-qPCR analysis of *NAMPT* expression in P493-6^MYChigh^ cells, P493-6^MYClow^ and P493-6^MYClow^ cells stimulated with IL10, CpG, IL10+CpG, IL-21, CD40L or F(ab’)2 α-IgM for 24 h. Mean value of triplicates are presented as 2^-ΔΔCT^ relative to P493-6^MYClow^ ctrl cells. **(B)** NAMPT protein amounts in P493-6^MYChigh^ cells and in P493-6^MYClow^ (Ctrl) cells, and the latter stimulated with IL10, CpG, IL10+CpG, or F(ab’)2 α-IgM for 24 h. Quantification of NAMPT protein amounts is shown in relation to α-tubulin. Mean values from three independent experiments are shown. A representative immunoblot is shown in **SUPPLEMENTAL FIGURE 8A**. **(C)** Changes in total NAD(H) in P493-6 cells treated as described in (A, B). Note highest stimulation with IL10+CpG. RLU: relative luminescence units. **(D)** Glycolysis and OxpHos are differently involved in P493-6 cells after stimulation. SCENITH (single-cell energetic metabolism by profiling translation inhibition) was performed to characterize metabolic changes in P493-6 cells stimulated by IL10+CpG, CD40L or F(ab’)2 α-IgM for 24 h. 2DG treatment shows the impact of glycolysis, whereas Oligomycin treatment allows to estimate OxPhos. Incubation with both 2DG and Oligomycin completely abrogates ATP production including fatty acid and amino acid oxidation capacity (n = 3 with each three technical replicates each). **(E)** NAMPT inhibition with FK866 and OT-82 significantly reduces cell doubling of P493-6^MYChigh^ cells, and of P493-6^MYClow^ cells stimulated with IL10+CpG (n = 3 with each three technical replicates). **(F)** NAMPT protein amounts (relative to β-actin) in human primary B cells (wo/w) stimulation with IL10, CpG, IL10+CpG or F(ab’)2 α-IgM/IgG for 24 h. **(G)** Representative immunoblot analysis of NAMPT and ß-actin protein in primary human B cells wo/w stimulation as in E), and quantification against β-actin. **(H)** Relative amounts of total NAD(H) and its depletion in human B cells from four independent healthy blood donors after NAMPT inhibition with FK866 (50 nM) or OT-82 (25 nM). Note the increase of total NAD(H) after 36 h cell culture (ctrl), and especially by IL10+CpG stimulation, which are both abrogated by NAMPT inhibition. Compare low relative total NAD(H) of human B cells with that from cHL cells (**SUPPLEMENTAL FIGURE 8B**) (mean ± s.d.). p values* p < 0.05; ** p < 0.01; *** p < 0.001; **** p < 0.0001 **(I)** Transmission electron microscopy (TEM) of primary human B cells stimulated with IL-10+CpG and treated with 50 nM FK866 or 25 nM OT-82 NAMPT inhibitor vs. control (DMSO) for 48 h. Note the massive increase in cytoplasm and the complex mitochondrial networks in the IL10+CpG-stimulated control cell. FK866 and OT-82 inhibit the augmentation of the cytoplasm, and FK866 induces perinuclear edema but to a lesser extent than in unstimulated B cell (compare FIGURE 3B). Signs for mitochondrial pyknosis as in cHL cells are rare. Bar = 1 µm

Next, we also incubated resting primary B cells from healthy donors for 24h with stimuli listed above. CpG stimulation alone increased NAMPT protein amounts stronger than IL-10 or α-human IgM & IgG F(ab’)2 (**FIGURE 5F, G)**. The combination of IL10+CpG induced the strongest increase in NAMPT protein. Not uncommon for primary cells, we detected variations among the four different blood donors in response to IL10+CpG (**FIGURE 5F**). In line with the data from P493-6^MYClow^ cells, total NAD(H) was also increased following IL10+CpG stimulation of primary B cells. However, the levels of NAD(H) in resting B cells were very low immediately after purification and increased spontaneously during cell culture, indicating an unavoidable effect of cell culture. (**FIGURE 5H** – compare unstimulated vs. ctrl). The increase in total NAD(H) by IL10+CpG stimulation was significant and abrogated by NAMPT inhibition.

In addition, the ultrastructure of IL10+CpG stimulated primary human B cells was investigated with TEM in the presence or absence of NAMPT inhibitors. IL10+CpG stimulation for 48h was associated with typical signs of cell growth. The increase in cytoplasm was particularly striking, leading to an enlargement of the cells. In the cytoplasm, a complex network of mitochondria became visible. Treatment with 50nM FK866 or 25nM OT-82 in IL10+CpG-treated cells showed reduction of cellular protrusions. Perinuclear edema was visible, too. Edema, however, was less pronounced, and hardly visible in OT-82 treated cells (**FIGURE 5I)**.

### Targeting metabolic vulnerability of cHL cells in a preclinical in vivo model

To test the effects of NAMPT inhibition on cHL growth in an *in vivo* setting, we used the chick CAM assay. This assay was shown to recapitulate important aspects of human lymphoma progression ^27^. Cells pretreated with FK866 or OT-82 for 24 h were applied on embryonic day 10 CAM and grown for four to six days. *In ovo* lymphomas were characterized morphometrically and histologically to define their volume and the interactions of lymphoma cells with lymphatics and blood vessels. In both, L-428 and L-1236 *in ovo* lymphomas, NAMPT inhibition was associated with a significant reduction in tumor diameter and volume (**FIGURE 6A-D**). In addition, we used a recently developed score system to measure hemorrhages in lymphomas ^47^. The multiple bleedings observed in L-428 lymphomas were significantly reduced following NAMPT inhibition, indicating decreased aggressiveness of the tumor cells (**FIGURE 6E**). Tissue sections were prepared from all *in ovo* lymphomas and stained with Masson-Goldner trichrome (**FIGURE 6F-K**). L-428 cells formed a very dense tumor and completely invaded the CAM stroma. Numerous sites of bleeding were visible.

**FIGURE 6:**
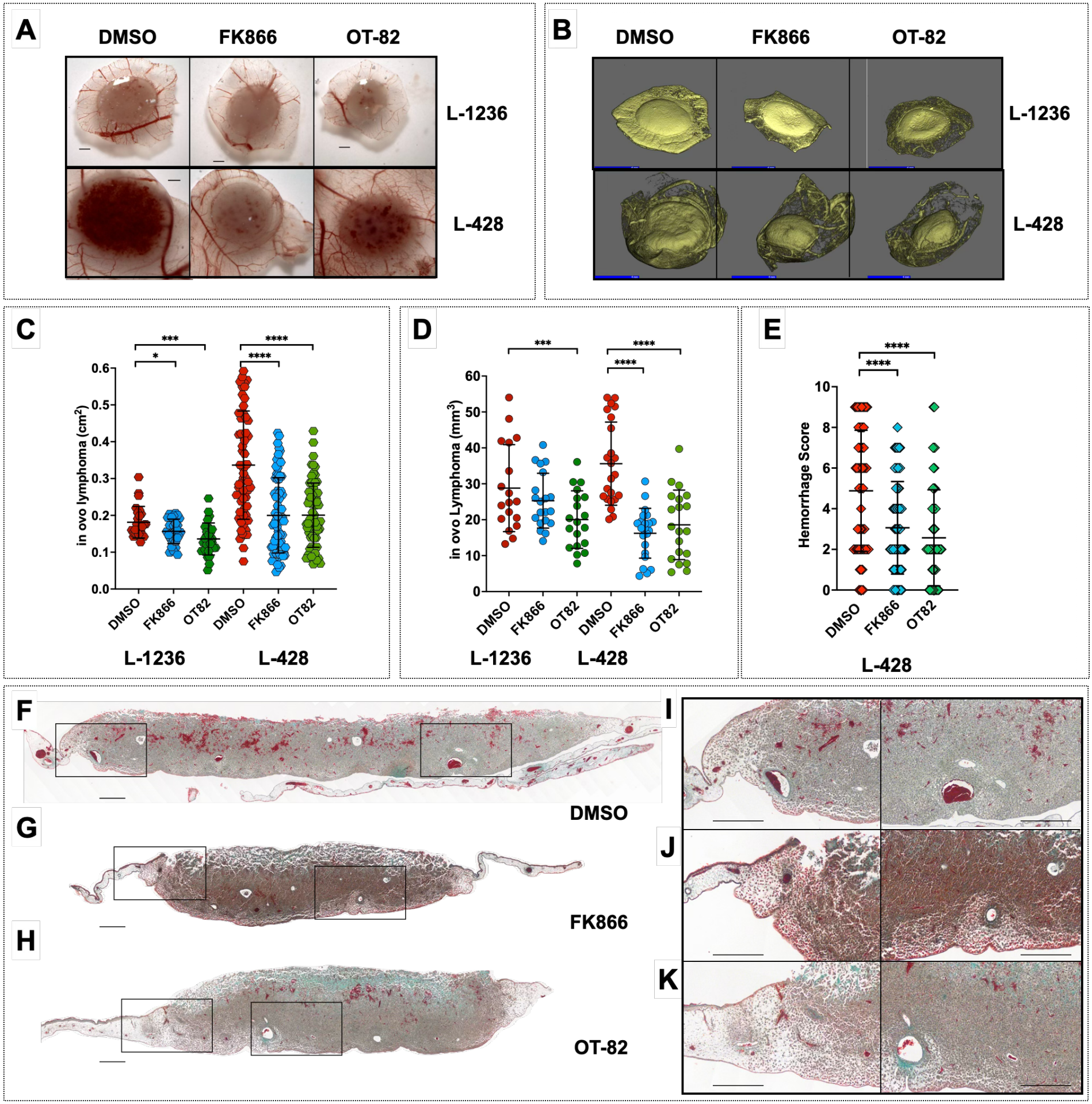
*In ovo* xenografted cHL cells show reduced growth after NAMPT inhibition. **(A)** cHL cells were pretreated with NAMPT inhibitors FK866 (50 nM) or OT-82 (25 nM) for 24 h before inoculation. L-1236 and L-428 lymphomas were inoculated on embryonic day-10 CAM and harvested after four (L-428) or six (L-1236) days of tumor growth, respectively. Representative stereo-microscopic photos at 7.8x magnification are shown. Note decreased size and reduced bleedings in NAMPT inhibitor-treated tumors. Bars = 1 mm in both L-1236 and L-428 lymphomas. **(B)** Volume-rendered Micro-CT data sets of typical *in ovo* lymphomas of L-428 and L-1236 cells pretreated with DMSO (left) or with FK866 (middle) or OT-82 (right). Tumor volume is decreased after inhibitor treatment. Bars = 4 mm. **(C-E)** Quantification of tumor area (C), tumor volume (D) and hemorrhage (E). Statistical evaluation was performed by two-way Anova analysis of variance and Tukey’s multiple comparison test. Significance levels are shown compared with respective DMSO controls, * p < 0.05, *** p < 0.001, and **** p < 0.0001. **(F-K)** Tissue sections of L-428 CAM lymphomas stained with Masson-Goldner trichrome. NAMPT inhibitor treatment resulted in reduced tumor size, reduced tumor cell density and less frequent bleeding as compared to DMSO controls shown in (F,I). Bar = 300 µm in F-K. See also **SUPPLEMENTAL FIGURE 10** for Masson-Goldner trichrome staining of L-1236 tumors.

After inhibitor treatment, tumors were less dense and part of the CAM stroma remained free of tumor cells (**FIGURE 6I-K**). The L-1236 tumors were generally smaller and less dense and the lytic capabilities of the cells were lower than those of the L-428 cells. Therefore, a larger amount of Matrigel, which was used during the application of the cells, was still present (**Suppl. FIGURE 10**). In summary, L-428 cells behave more aggressively. In both cell lines, the tumor burden and aggressiveness appeared to be significantly reduced after NAMPT inhibition.

## Discussion

Although treatment options for cHL patients, including those with relapsed disease, have considerably improved over the last few decades, the side effects associated with most current chemotherapy and radiotherapy regimens remain a major clinical concern. Furthermore, for patients with multiple relapses the prognosis is particularly poor, deeply arguing for alternative treatment options that may help to prevent relapse. Importantly, a better understanding of the cHL cell metabolism provides knowledge for both the development of new treatment options and the improved stratification of cHL by PET/CT into risk groups ^17^. Our findings reveal that NAMPT-mediated NAD^+^ synthesis is a vital metabolic requirement for cHL cells.

For the first time, we demonstrate how cHL cell lines respond to NAMPT inhibition by distinct chemical inhibitors. We used diverse techniques to monitor metabolism in living cells, which may have a wider clinical impact. In addition to the more extensively studied multiple myeloma and leukemias, NAMPT was recently also identified as a promising therapeutic target in certain subtypes of diffuse large B-cell lymphoma ^19,21,22,47,48^. Thus, our observations highlight the importance of NAD^+^ metabolism in hematological malignancies. As cHLs originate from B cells in most cases, it was also important to demonstrate a regulatory circuit for NAD^+^ metabolism and NAMPT in primary resting and activated human B cells. This is important in order to reveal potential side effects of targeting NAMPT. We extended a model (P493-6 cells) to study NAD^+^ metabolism in resting, activated and MYC/STAT3-p65 NF-κB transformed B cells ^5,41^.

Our studies on P493-6 B cells and primary human B cells of healthy blood donors reveal that resting B cells have low levels of NAMPT and NAD(H). Expression of NAMPT increases during activation with certain stimuli. This supports the view that, in addition to the proto-oncogene *MYC*, the combined activity of Jak/STAT and p65/RELA, as demonstrated by IL10+CpG stimulation, promotes NAMPT expression and NAD^+^ metabolism ^5,41,44^. Thus, we identified a new regulatory circuit for NAMPT and NAD^+^ metabolism in both activated B cells and lymphoma cells. Importantly, levels of NAMPT/NAD(H) in activated B cells are lower than those in most cHL cell lines, which further supports the view of aberrantly high NAMPT expression and NAD^+^ metabolism in lymphoma cells ^4,7^. The possible existence of a therapeutic window is also supported by our TEM studies. These demonstrate massive shrinkage and pyknosis of the mitochondria, followed by necrosis, after NAMPT inhibition. In primary B cells, the effects were milder (intracellular edema), which is in accordance with published data on HR-MDS HSPCs and their precursor cells ^49^.

We demonstrate severe changes of the metabolism of cHL cell lines when NAMPT is targeted. We reveal significant changes in overall enzymatic activity consistent with a reduced pool of NAD(P)H being available for enzymatic reactions. Strong perturbations were especially observed by NAD(P)H-FLIM in the PDH-like lifetime group and NOX. This differs from previous observations in RAMOS cells.

In RAMOS BL cells, NAD(P)H bound to the PDH-like lifetime group is not altered by NAMPT inhibition ^35^. Thus, we propose that, unlike RAMOS cells, NAD^+^ depletion in cHL cells strongly impacts the activity of mitochondrial pathways, including OxPhos, which is central to ATP production. This is also consistent with our OCR and ECAR measurements. It has recently been shown that cHL cells also use aerobic glycolysis ^6^. Here we provide additional evidence that limitations in OxPhos can result in increased glycolysis, which depends on NAMPT and NAD^+^. After NAMPT inhibition, glycolysis is the first process to cease, resulting in a strong shift in the metabolic profile of cHL cells towards an OxPhos-dependent state. Importantly, we demonstrate that OxPhos in cHL cells strongly depends on NAD⁺, as revealed by changes in OCR and the redox ratio of NAD(P)H/FAD. At complex IV (cytochrome c oxidase), the final step of OxPhos, molecular oxygen serves as the terminal electron acceptor and is reduced to water. Whether NAMPT inhibition is affectis the osmotic balance of the mitochondria/cHL cells needs further comprehensive analysis, although the observed edema could propose this.

In contrast to the decreasing PDH-like lifetime group fraction observed in our NAD(P)H-FLIM analysis, the NADPH fraction binding to the NOX enzyme family increased in cHL cells after NAMPT inhibition. An increased NOX level was also observed after FK866 treatment in RAMOS BL cells ^35^. Activated NOX produces ROS (reactive oxygen species), which can directly damage mitochondria, leading to loss of mitochondrial function. Elevated NOX activity indicates increased oxidative stress after NAMPT inhibition and highlights a common effect of NAD⁺ depletion in tumor cell lines. ^35^.

Notably, our NAD(P)H-FLIM analysis revealed no changes in the LDH-like lifetime group in cHL cells. This is in contrast to observations in RAMOS BL cells following NAMPT inhibition ^35^. The LDH-driven cytosolic pathway could not be detected in cHL cells from the beginning. This indicates that mitochondrial pathways are dominant in L428 and L1236 cells. However, this does not exclude the possibility of subordinate LDH activity leading to lactate production, as demonstrated by our real-time analysis of the pyruvate to lactate conversion. This analysis showed that lactate production is compromised in cHL due to a shortage of NAD(H). Lactate production can be restored by NMN or, as previously observed, by NADH ^35,39^. This shows that NAD^+^ depletion causes reduced lactate production which is NADH-dependent. This is specific because inhibition of LDH by GNE-140 was associated with increased NADH, as demonstrated by flow cytometry using the optical redox ratio NAD(P)H/FAD. Indeed, different assays support the idea that cHL cells characterized by OxPhos produce lactate and exhibit additional Warburg effect by converting glucose into lactate.

Our TEM investigations show that NAMPT inhibition exhibits cytotoxicity towards cHL cells by massive mitochondrial condensation and shrinkage (pyknosis) followed by necrosis, notably without blebbing, cell shrinkage, autophagosome production, or increased cytochrome c release. This is important, as in other hematological malignancies, the cytotoxic effect of NAMPT inhibition has been explained by various forms of cell death ^18,20–22,32,50^. The distinction between various forms of cell death appears to be context-dependent ^51,52^. The herein observed high NOX-activity is most probably involved in the generation of reactive oxygen species (ROS), may hint towards a high basal autophagy. Although NOX activity increases further after NAMPT inhibition an increase in autophagy in cHL cell lines was not observed by TEM or LC3I-II, unlike the enhanced autophagy in adult T-cell leukaemia/lymphoma following FK866 treatment ^53^. Thus, we conclude that NOX activity cannot unequivocally be associated with autophagy, but rather a hallmark of cellular stress response.

In conclusion, as several NAMPT inhibitors have reached the clinical development stage, our study provides deeper insights into the metabolism of cHL cells, their metabolic plasticity and particularly the NAD^+^ metabolism, demonstrating that this is a targetable vulnerability. Further studies are needed to determine the potential benefits in cases of recurrent, relapsed or treatment-resistant cHL, but our preclinical model (CAM) provides initial indications for clinical applications. Furthermore, deeper insights into the metabolism of primary B cells, especially the NAD^+^ metabolism, can be of vital interest in understanding antibody-mediated immune responses or in the treatment of B-cell-associated autoimmune processes ^29,54^.

## Financial support

This work was funded in part by the Brigitte und Dr. Konstanze Wegener-Stiftung, the Stiftung der Georg-August-Universität/Kubeschka-Stricker-Wirth – Stiftung and from the Deutsche Forschungsgemeinschaft (DFG, German Research Foundation) project KU 954/23-1 (grant number 535031387) for D.K.

R.A.N. acknowledges financial support from the Deutsche Forschungsgemeinschaft (DFG, German Research Foundation), grant FOR 5660 “B cell metabolism and signalling”, project NI1167/9-1 (grant number 505372148), SPP2332, project NI1167/7-1 (grant number 492009137) and SFB1444, project P14 (grant number 427826188).

S.G. acknowledges financial support from the Max Planck Society and Deutsche Forschungsgemeinschaft (DFG, German Research Foundation) (grant number 535031387). This project has received funding from the European Research Council (ERC) under the European Union’s Horizon 2020 research and innovation program (Grant agreement No. 949180).

C.W. was funded by Deutsche Forschungsgemeinschaft (DFG) through the Collaborative Research Center 1286/2 (project A04) and the Collaborative Research Center 1690/1 (Project A05).

The transmission electron microscope JEM1011 (JEOL) and the used flow cytometry equipment (BD LSRFortessa X-20) was funded by the Deutsche Forschungsgemeinschaft (DFG, German Research Foundation) – Project number 130725592/442249343.

## Competing Interests

All authors declare that no conflict of interest exists. SG is co-founder of MagniKeen and holds IP for hyperpolarization methods and molecular precursors.

## Acknowledgements

We are very thankful to C. Zelent, B. Manshausen and R. Uecker for their excellent technical assistance.

## Author Contributions

WB, LMJ, FvB, MV, PS, StSc, AN and IGG did most of the experiments with RL and RN contributing to specific experiments as FLIM, LKM, WB, DM, GGR and SG to PHIP-NMR, SaGa and CD to Micro-CT analysis, NS and RK to BH3-profiling and FvB, ML, MV, CW and JW to the CAM assay and TE microscopy, LMJ, WB, MV, RN, RL, SG, JW, RK, DK designed the research, analyzed and interpreted data, and wrote the finally approved manuscript.

## Data Availability Statement

The phasor analysis routine [68] is available on GitHub (https://github.com/ulbrica/Phasor-FLIM). Its extension for enzyme activity allocation can be found ibidem under: (https://github.com/RLeben/phasorFLIM_enzymeAllocation).

## Supplemental Figures and Material and Methods

**Supplemental Table 1:** EC50 values of OT-82 in various cHL cell lines after 72h as estimated by cell counting and a fluorometric method that measures cell viability through the enzymatic reduction of resazurin to resorufin.

|  | cell number |  | metabolic assay (Resazurin) |  |
|  | EC<sub>50</sub> (nM) | R<sup>2</sup> | EC<sub>50</sub> (nM) | R<sup>2</sup> |
|---|---|---|---|---|
| **L-428** | 23,6 | 0,76 | 15,72 | 0,88 |
| **L-540** | 10,91 | 0,80 | 5,62 | 0,94 |
| **L-1236** | 12,62 | 0,69 | 5,39 | 0,80 |
| **HDLM-2** | 3,24 | 0,84 | 8,95 | 0,89 |

**Supplemental Figure 1:**
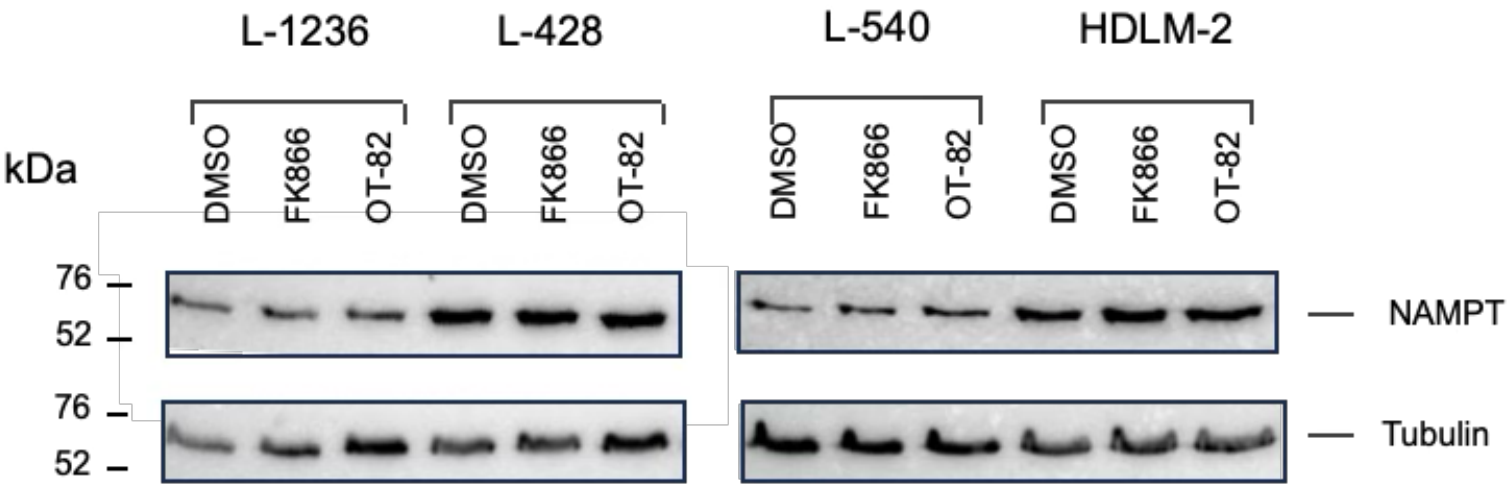
Immunoblot analysis of NAMPT protein amounts in the presence or absence of NAMPT inhibitors. After 24 h treatment with 50 nM FK866 or 25 nM OT-82, neither reduction nor increase in the amount of NAMPT is observed. Tubulin served as a control.

**Supplemental Figure 2:**
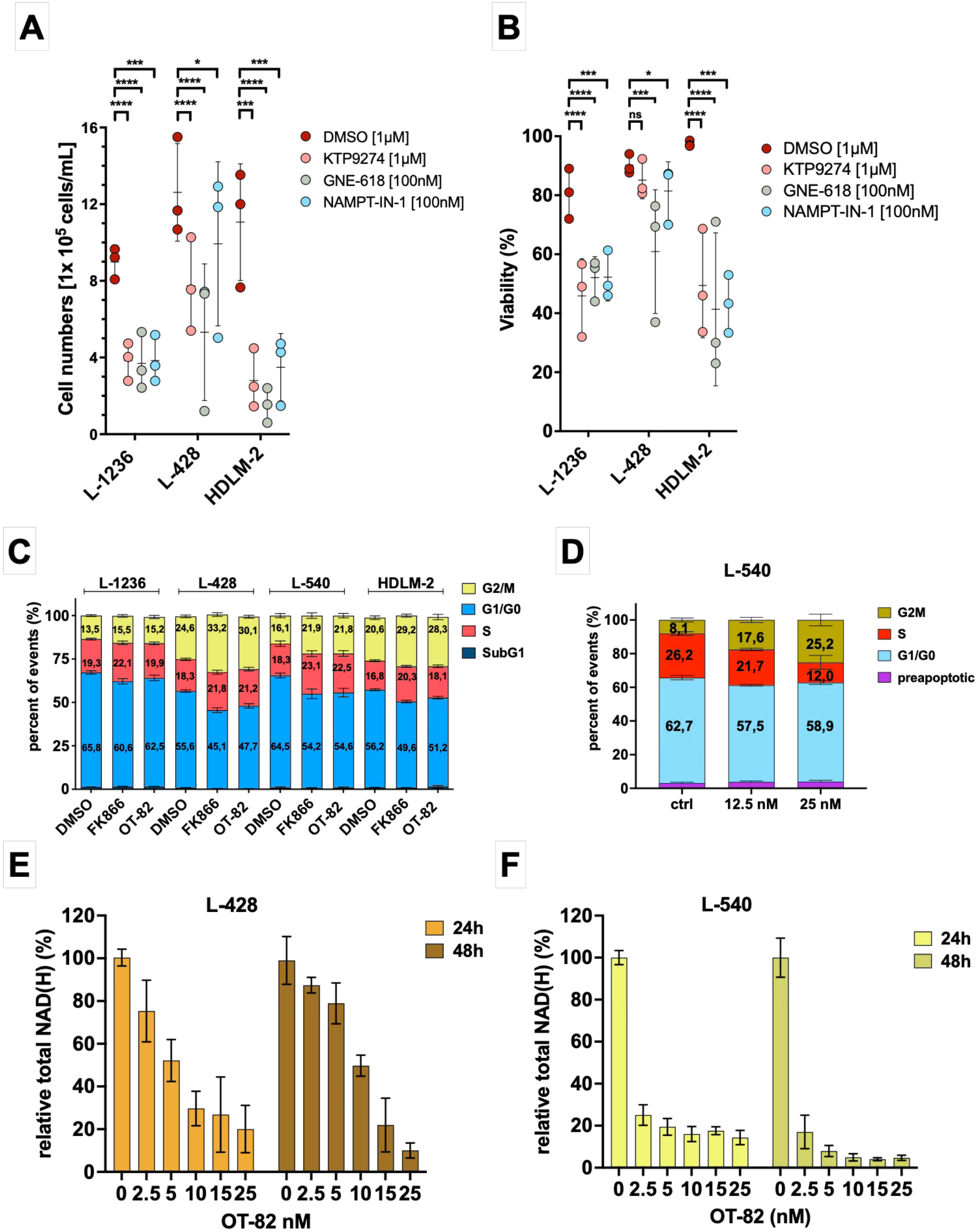
Distinct NAMPT inhibitors strongly affect cell numbers of cHL-cells, disrupt the cell cycle and in a dose and time dependent manner NAD(H) is decreased. Changes in cell numbers **(A)** and viability **(B)** of L-1236, L-428 and HDLM-2 HL-cell lines 72 h after treatment with NAMPT inhibitors KPT-9274 (1 µM), GNE-618 (100 nM) and NAMPT-IN-1 (100 nM), analyzed with Neubauer chamber using trypan blue staining. Significant reduction of cell numbers as compared to DMSO controls was detected. This further supports the toxic effect and specificity of NAMPT inhibition in HL cells. Values are shown as relative cell numbers (mean ± s.d.) of 3 independent experiments (n = 3). Significance levels are given as * p < 0.05, ** p < 0.005, *** p < 0.001 and **** p < 0.0001. **(C)** A G2/M cell cycle arrest at different degrees was observed by treating cells with FK-866 or OT-82 for 48h using a Zombie Green /Hoechst33342 staining and flow cytometry to monitor cell cycle phases. Strongest effects were observed in L-428, L-540 and less pronounced in L-1236 and HDLM-2 cells (n>3). **(D)** Changes in replication by NAMPT inhibition (OT-82) as monitored by EdU labeling and Hoechst33342 staining using flow cytometry demonstrated a dose dependent S-phase disruption and G2/M cell cycle arrest in L-540 cells (n=3). In L-428 (**E**) and L-540 (**F**) HL cells NAD(H) amount is decreased by Inhibition of NAMPT in a time (24, 48h) and dose dependent manner (n=3).

**Supplemental Figure 3:**
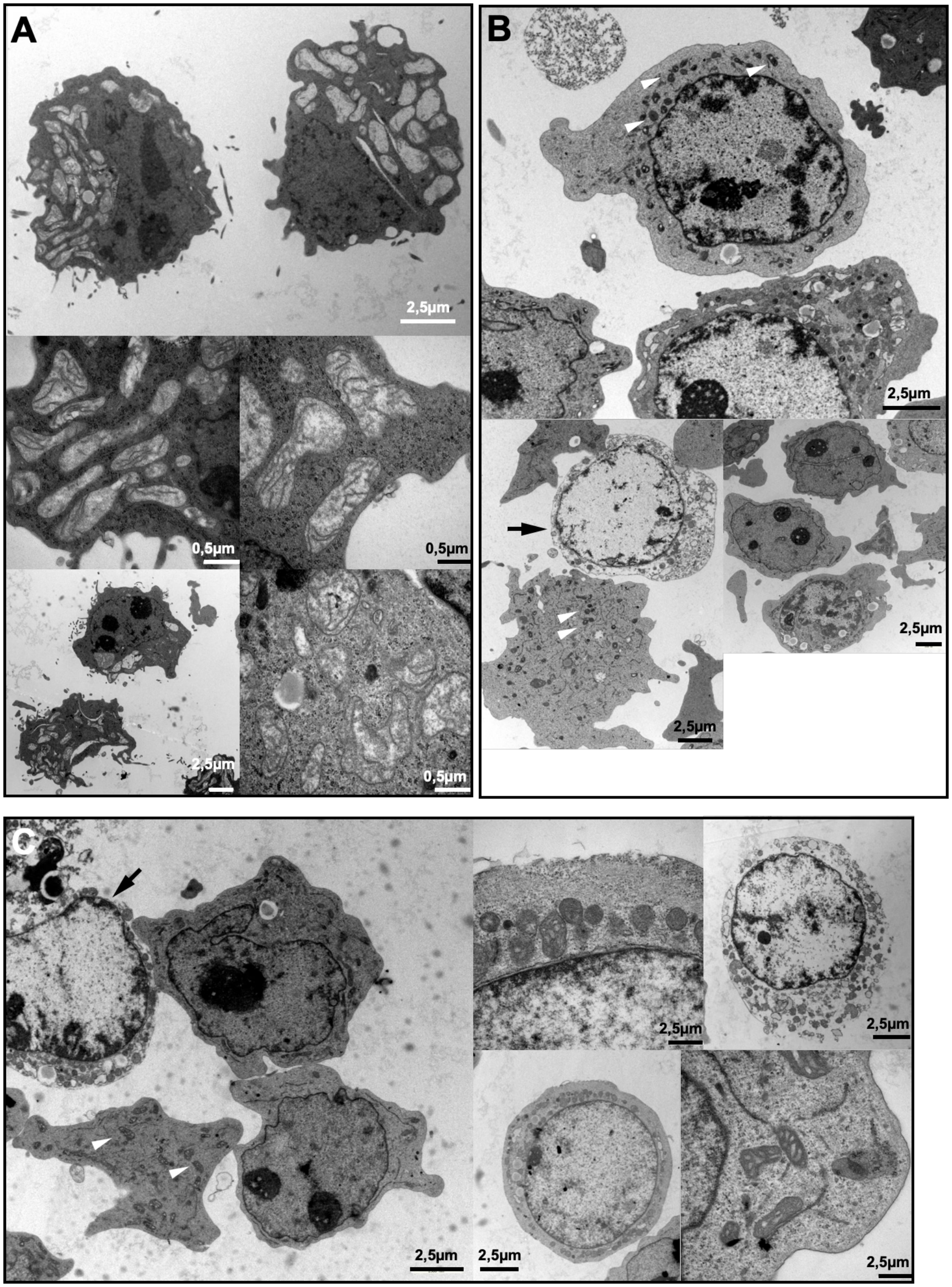
NAMPT inhibition causes strong morphological changes in cHL cells and induces. Transmission electron microscopy (TEM) of L-428 cells without or with NAMPT inhibition for 48 h. **(A)** L428 DMSO control cells usually have a rounded and indented shape, often a notched nucleus, and multiple large nucleoli. The cell surface is characterized by numerous protrusions, which can be lamellar or filopodial. The cytoplasm contains a large number of large mitochondria, which are mostly concentrated at one ‘pole’ of the cells. Shape of mitochondria is variable, from typical rod-shaped to u-shaped, triangular, club-shaped, and indented. Mitochondria are up to 2 µm long and contain a light granular matrix. The outer membrane appears to be regularly formed, but the inner membrane and the structure of the cristae show great variability among mitochondria within a cell. In parts of the mitochondria cristae can be regularly seen, in others they are sparse or absent. **(B)** After 48 h of FK866 application, successive changes in cell morphology can be observed. L428 cells and their nucleus rounded off. Surface differentiations are lost. The mitochondria become significantly smaller and their matrix denser (white arrowheads). They are evenly distributed around the nucleus. Again, typical signs of necrosis (black arrow) become visible such as pale cytoplasm and pale nucleus with peripheral heterochromatin accumulation. **(C)** Very similar results were observed after treatment with OT-82 for 48 h. The cells lose their surface differentiation and become rounded. The nucleus also becomes rounded and heterochromatin accumulates in the periphery. Mitochondria become significantly smaller and their matrix denser (white arrowheads). They are almost regularly distributed around the rounded nucleus. The cells eventually dissolve. The nucleus and cytoplasm become light and the cell membrane disintegrates. For both NAMPT inhibitors, shrinkage of mitochondria and densification of their matrix is a typical element of the mechanism of action. In sum, typical signs of necrosis are observed.

**Supplemental Figure 4:**
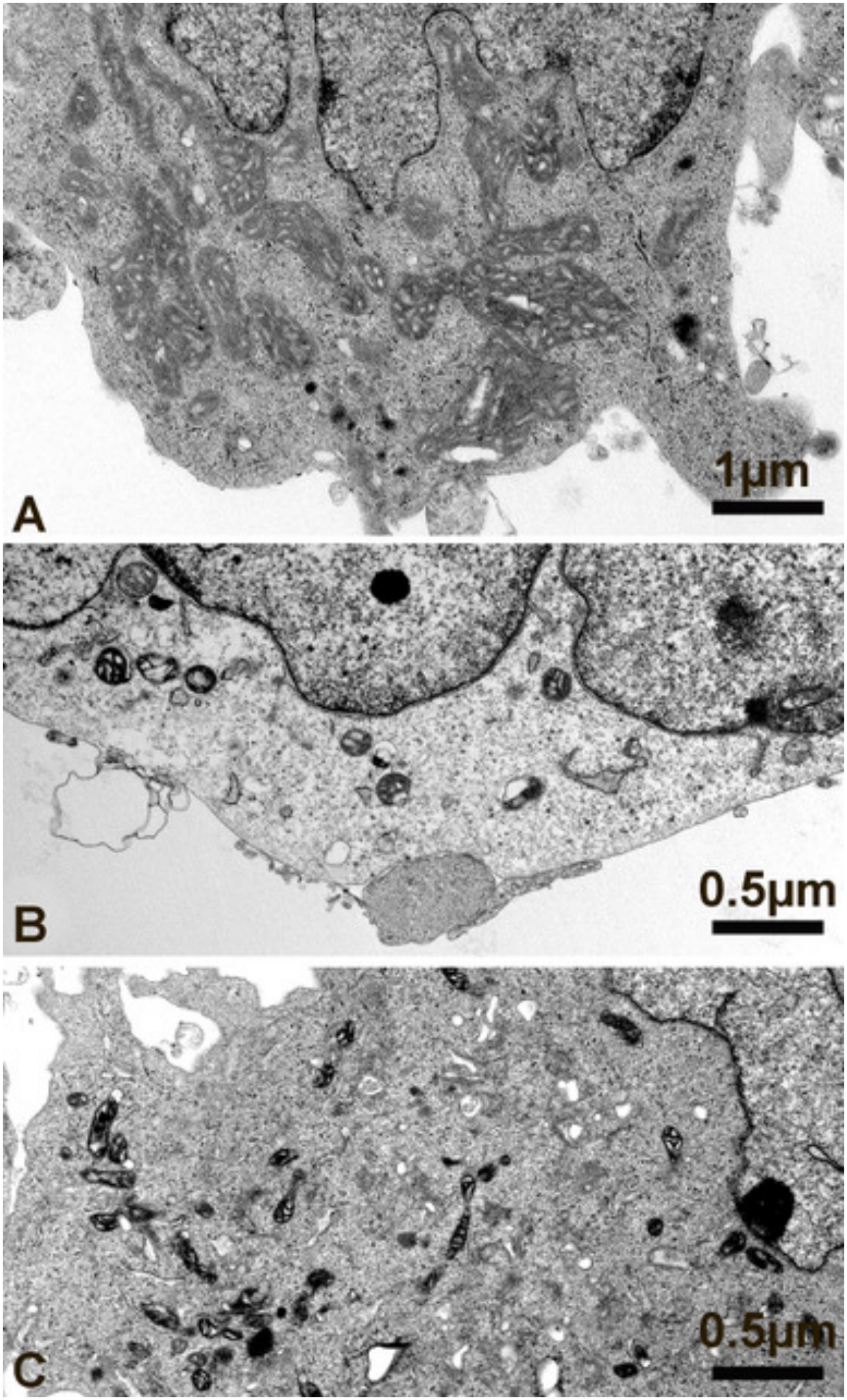
Transmission electron microscopy of L-1236 cells treated with NAMPT inhibitors for 48 h demonstrating mitochondrial pyknosis. A) DMSO control; B) FK866; C) OT82. Shown are at a higher magnification the shrinkage and condensation of the mitochondria after NAMPT inhibition.The control cells possess an extensive, branched network of mitochondria (A). In the cells treated with the inhibitors, the mitochondria are scattered, significantly reduced in size, and have a condensed matrix (B,C). This mitochondrial pyknosis apparently initiates cell necrosis.

**Supplemental Figure 5:**
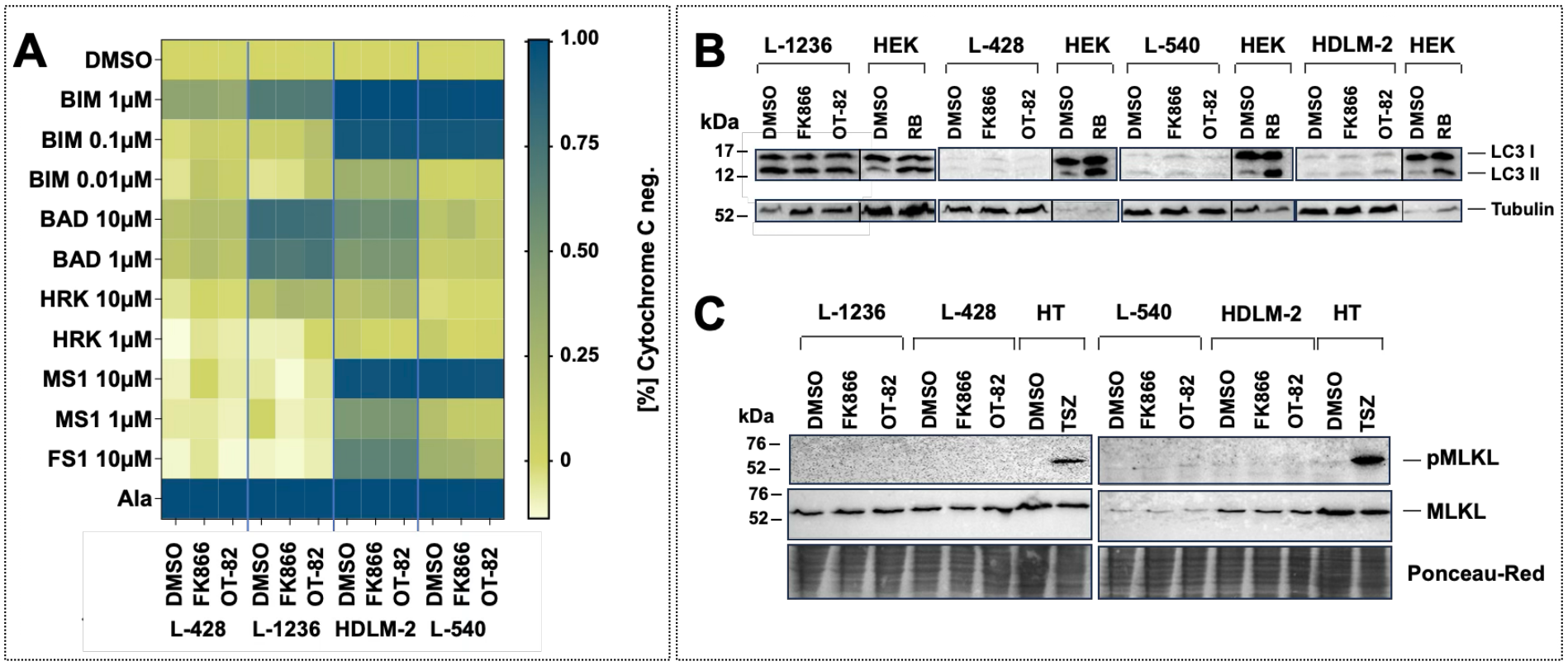
NAMPT inhibition causes necrosis of HL cells: investigation of apoptosis, autophagy, necroptosis, and necrosis in HL cell lines following treatment with FK866 or OT-82. **(A)** Mitochondrial apoptosis in relation to NAMPT inhibition was studied by cytochrome c release. In parallel a library screen of synthetic peptides (BH3-profiling) to determine the functional relevance of BCL2 family members in the mitochondrial apoptosis machinery in relation to NAD^+^ metabolism was performed. cHL cells were pretreated with NAMPT inhibitors for 24 h and further incubated with BH3-profiling peptides BIM, BAD, HRK, MS1 and FS1 at indicated concentrations. Cytochrome c release was measured by flow cytometry. Data are presented as a heatmap (n = 3). No effect of NAMPT inhibition by FK866 or OT-82 on non-peptide-induced cytochrome c release (DMSO control) was observed. cHL cells responded differently and with different sensitivity to BH3-peptides (BIM, BAD, HRK, FS1, and MS1). HDLM-2 and L-540 cells showed strong cytochrome c release upon stimulation with BIM and MS1 peptides. The response to the BAD peptide was strongest in L-1236 cells and lowest in L-540 cells. But peptide-mediated cytochrome c release was unaffected by NAMPT inhibition. **(B)** Western blot analysis of HL cell lines L-1236, L-428, L-540 and HDLM-2 for the detection of autophagy. Cells were treated with 50 nM FK866, 25 nM OT-82 or solvent for 48 h. No changes in the ratio of LC3-I (16 kDa) to LC3-II (14 kDa) were observed indicating that autophagy was not altered by NAMPT inhibition. As positive controls, HEK-293T (HEK) cells were treated with 100 nM Rapamycin and 10 nM Bafilomycin A1 (RB) for 4 h. Note induction of LC3-II in HEK293 cells and basal autophagy in all cHL cell lines tested with highest amounts of LC3-II in L-1236 cells. This basal autophagy is in line with previous observations ^34^ **(C)** Western blot analysis of HL cell lines L-1236, L-428, L-540 and HDLM-2 for detection of necroptosis. Cells were treated with FK866, OT-2 or solvent for 48 h. No phosphorylation of MLKL was observed. HT29 cells (HT) were treated with TNFα, SM-164 and zVAD-fmk (TSZ) and served as positive control.

**Supplemental Figure 6:**
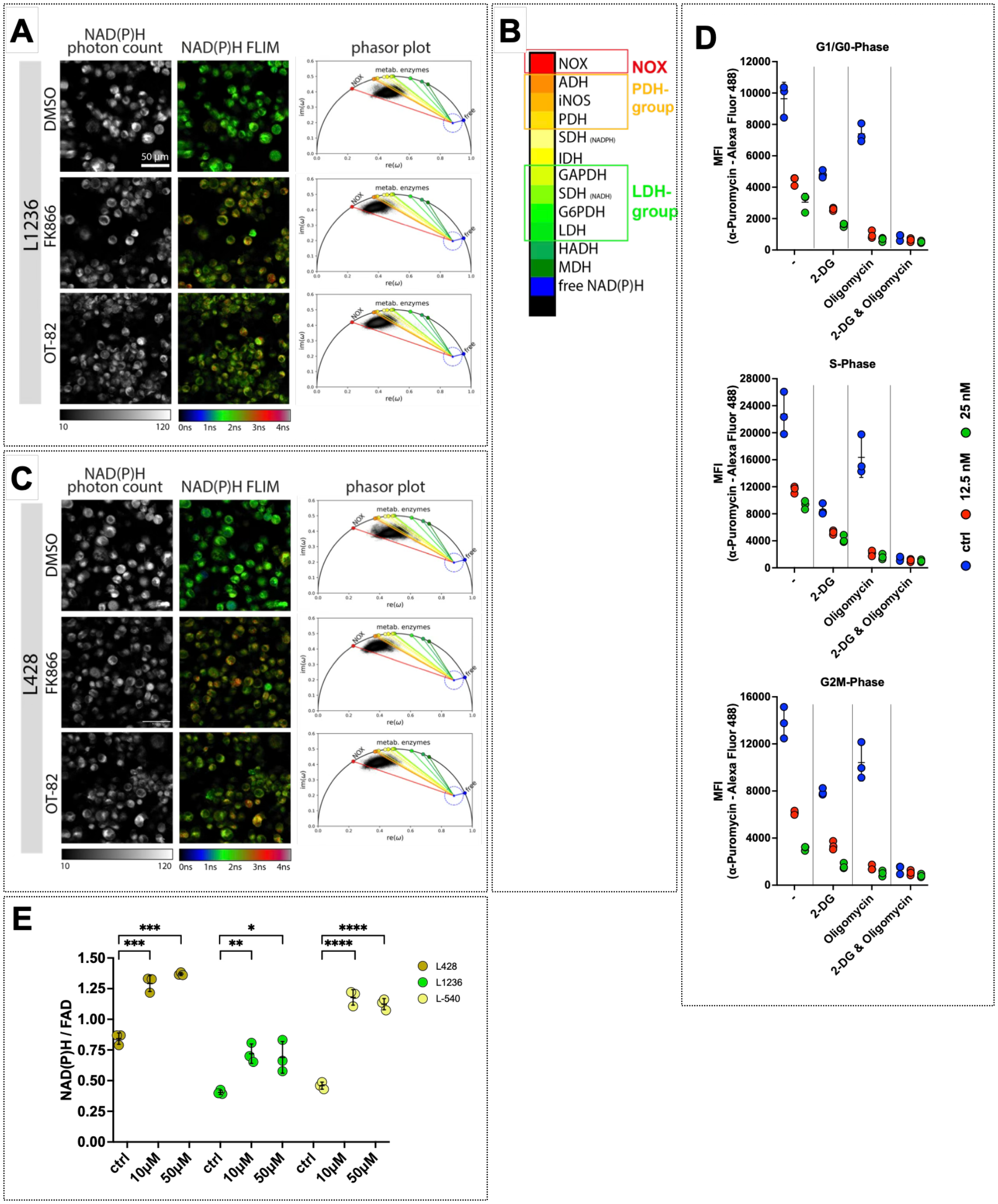
NAD(P)H fluorescence lifetime elongates upon NAMPT-inhibition in classical HL cells. **(A)** Representative microscopic images of L-1236 cells treated with DMSO (upper row), FK866 (middle row) and OT-82 (lower row). Images show NAD(P)H photon count (left column) and NAD(P)H-fluorescence lifetime images (right column) as well as corresponding phasor plots including the phase vectors pointing from unbound (free) NAD(P)H towards LDH, PDH or NOX. Scale bar indicates 50 µm and applies for all microscopic images in (A) and (C). The shown fields of view are the same as in FIGURE 3. **(B)** Color code of enzyme maps in phasor plots as well as in FIGURE 3. “Free NAD(P)H” is unbound NADH and NADPH (0.45 ns). “MDH” = NADH bound to malate dehydrogenase (1.24 ns). “HADH” = NADH bound to hydroxy acyl-coenzyme-A dehydrogenase (1.36 ns). “LDH“ = NADH bound to lactate dehydrogenase (1.60 ns). “G6PDH“ = NADH bound to glucose-6-phosphate dehydrogenase (2.005 ns). “SDH (NADH)“ = NADH bound to sorbitol dehydrogenase (2.01 ns). “GAPDH“ = NADH bound to glyceraldehyde-3-phosphate dehydrogenase (2.05 ns). “IDH“ = NADH bound to isocitrate dehydrogenase (2.17 ns). “SDH (NADPH)“ = NADPH bound to sorbitol dehydrogenase (2.26 ns). “PDH / CTBP1” = NADH bound to pyruvate dehydrogenase or C-terminal binding protein 1 (nuclear) (2.47 ns). “iNOS” = NADPH inducible nitric oxide synthase (2.55 ns). “ADH” = NADH bound to alcohol dehydrogenase (2.60 ns). “NOX” = NADPH bound to member of NOX family to activated NADPH oxidation (3.65 ns ^65^. **(C)** Same as in (**A**) but for L-428 cells. **(D)** Combined EdU cell cycle analysis with SCENTIH metabolic characterization of NAMPT inhibitor OT-82 treated L-540 cells. Dose dependent changes in cell cycle phases of L-540 cells analyzed by flow cytometry using puromycin labeling/staining, EdU labeling/staining in combination with Hoechst33342 staining. Shown are changes in glycolysis (2DG) or OxPhos (Oligomycin) during different cell cycle phases with and without OT-82 treatment. Overall, translational activity (SCENITH; α-puromycin-Alexa Fluor488; MFI -median fluorescence intensity) varied across cell cycle phases, being highest in the S phase and lower in the G2/M and G1/G0 cell cycle phases. In all cell cycle phases, ATP consumption during translation depends on both glycolysis and OxPhos with dominating glycolysis dependence (blue (ctrl)). NAMPT inhibition by OT-82 was associated with a dosis dependent reduction of the metabolic activity in all cell cycle phases (red/green). Importantly, in OT-82 treated cells the metabolic dependency shifted towards OxPhos. (n = 3). **(E)** The redox ratio of NAD(P)H/FAD is changed by treating cHL cells with a LDH inhibitor (GNE-140) in a dose-dependent manner. NAD(P)H and FAD were measured by flow cytometry in a label-free approach. Cells were incubated with corresponding amounts of DMSO, 10 or 50µM GNE-140 for 24 h (n=3).

**Supplemental Figure 7:**
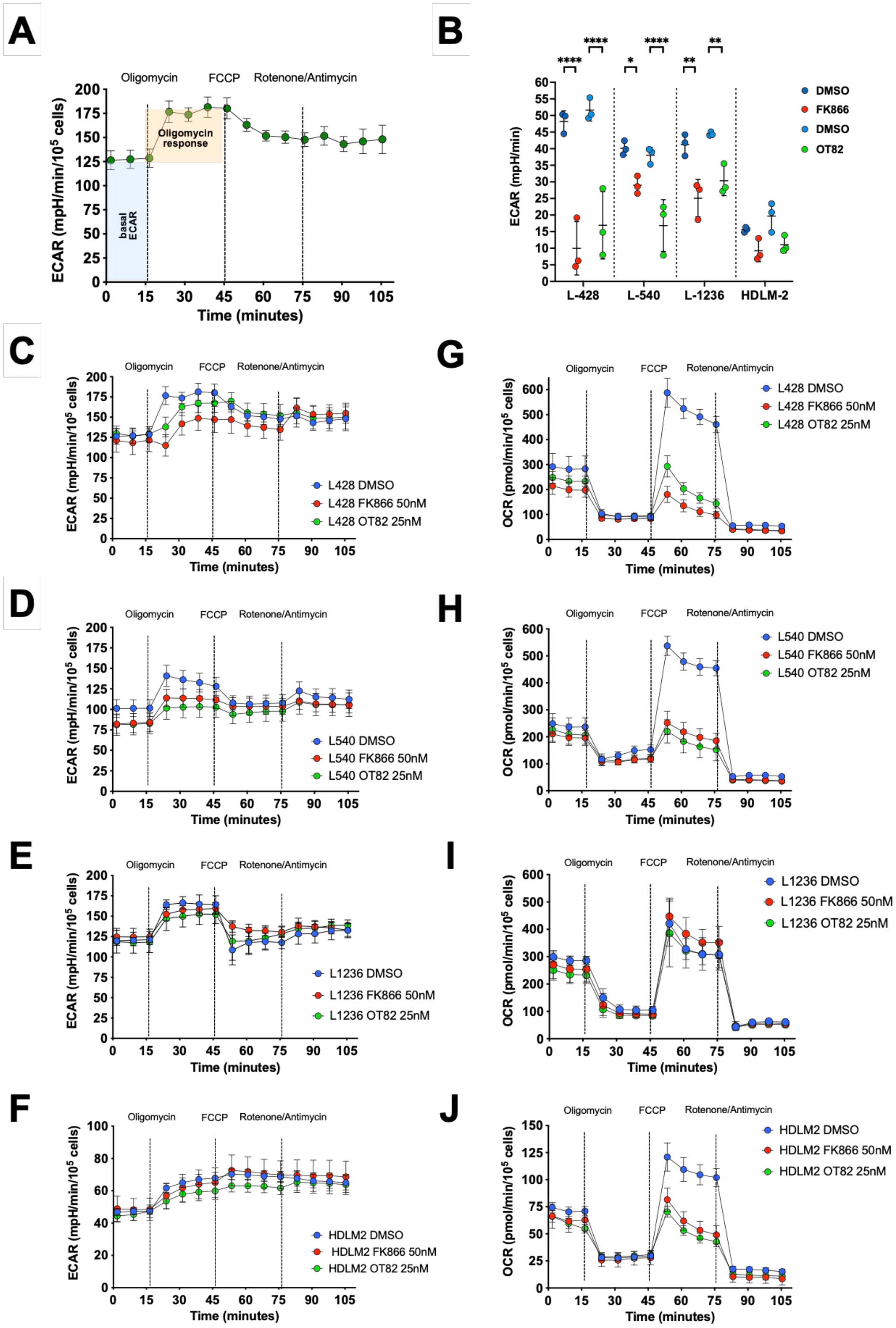
Investigation of changes in cellular metabolism (Mito stress test). Measurement of the oxygen consumption rate (OCR) and extracellular acidification rate (ECAR) in untreated and NAMPT inhibitor-treated HL cells. **(A)** Schematic presentation of different parameters which can be calculated from a Mito stress test measurements as described in the Suppl. Material and Methods. ECAR measurement was analyzed and the Oligomycin response defined (increased acidification after inhibiting OxPhos). Therefore, data are calculated to obtain the difference between the ECAR after Oligomycin inhibition and the basal extracellular acidification **(B)** ECAR was significantly reduced by NAMPT inhibition in cHL cell lines L-428, L-540 and L-1236 but less affected in HDLM-2 cells. Data taken from the same analysis using the Mito Stress Test assay as in (**C-F**) (**C-F, G-J**) Mitochondrial respiration and extracellular acidification (Mito Stress Test) were assessed after sequential addition of Oligomycin, FCCP and rotenone/antimycin A as described in the Suppl. Material and Methods. The figures **C, D, E, F** show representative ECAR data from one of three independent experiments of untreated and NAMPT inhibitor-treated L-428 (**C**), L540 (**D**), L-1236 (**E**) and HDLM-2 (**F**) cells. The figures **G-J** show representative OCR data from one of three independent experiments of untreated and NAMPT inhibitor-treated L-428 (**G**), L540 (**H**), L-1236 (**I**) and HDLM-2 (**J**) cells. Changes in basal respiration, ATP production or spare respiratory capacity are summarized in FIGURE 4A.

**Supplemental Figure 8:**
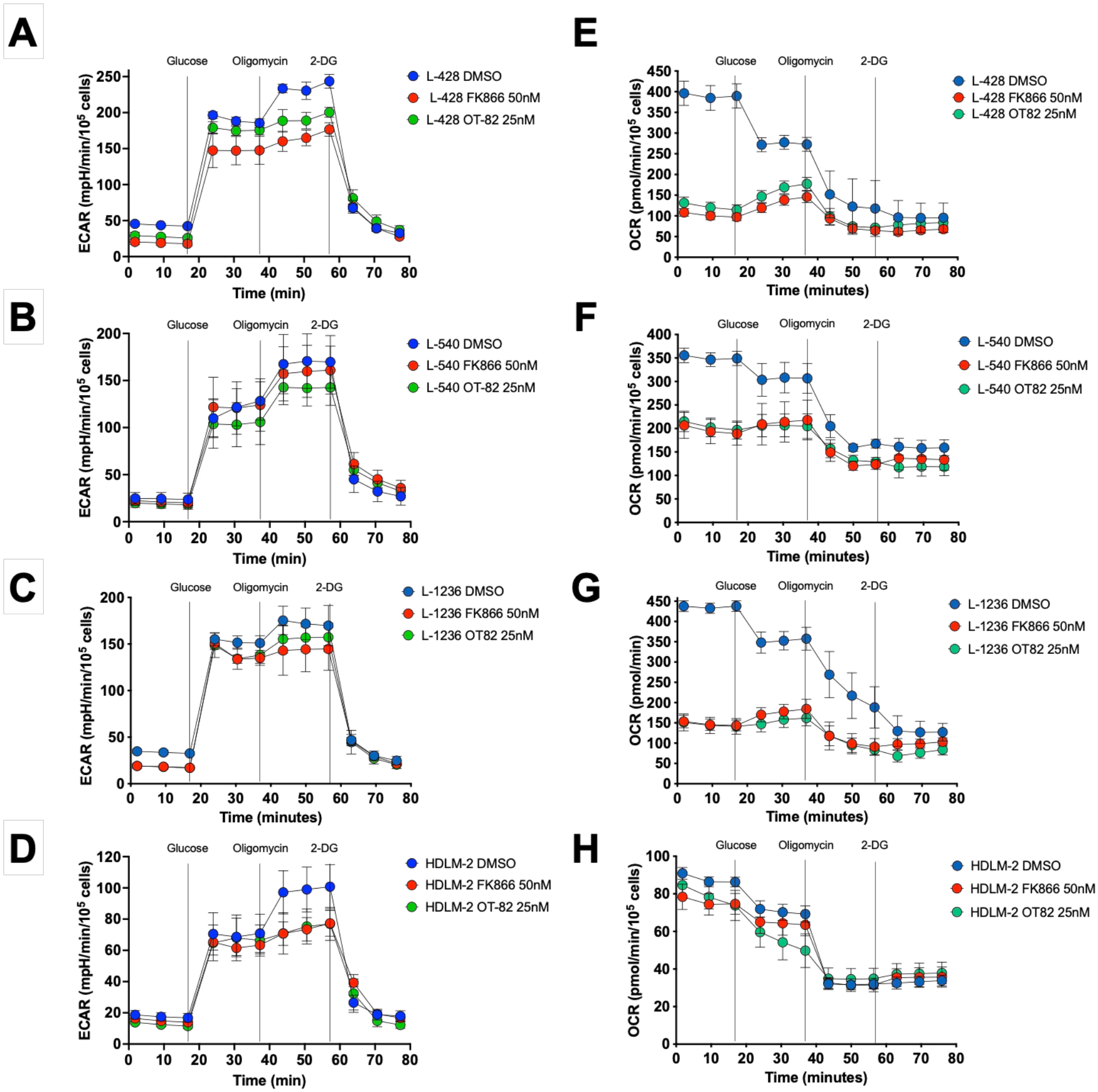
Investigation of changes in cellular metabolism after glucose depletion (Glyco stress test). Measurement of the oxygen consumption rate (OCR) and extracellular acidification rate (ECAR) in untreated and NAMPT inhibitor-treated HL cells. (**A-D**) Extracellular acidification and (E-H)oxygen consumption during different glycolytic conditions was assessed after glucose depletion and later sequential addition of glucose, Oligomycin and 2DG as described in the Suppl. Material and Methods. ECAR was measured after cells have been maintained in a glucose-free medium. Glucose is then added to define glucose metabolism, followed by the addition of Oligomycin to define glycolytic capacity and reserve and the analysis is stopped by adding 2DG to interrupt glycolysis completely. Data from one of three independent experiments of untreated and NAMPT inhibitor-treated L-428 (**A/E**), L540 (**B/F**) L-1236 (**C/G**), and HDLM-2 (**D/H**) cells. Changes in glucose metabolism, glycolytic capacities or spare glycolytic reserve are summarized in FIGURE 4B.

**Supplemental Figure 9:**
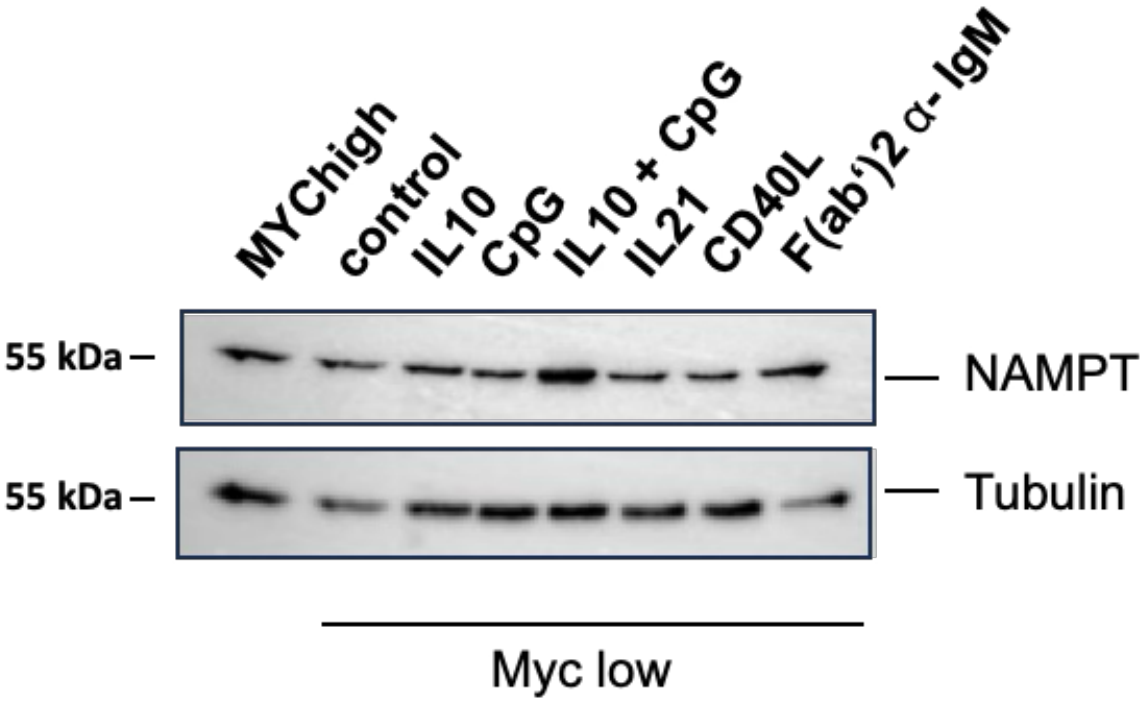
NAMPT protein amounts in P493-6 cells. **(A)** Representative immunoblot analysis of protein amounts of NAMPT and tubulin in P493-6 ^MYChigh^ B cells, and in P493-6 ^MYClow^ B cells after stimulation with IL10, CpG, IL10+CpG, or F(ab’)2 α-IgM for 24 h.

**Supplemental Figure 10:**
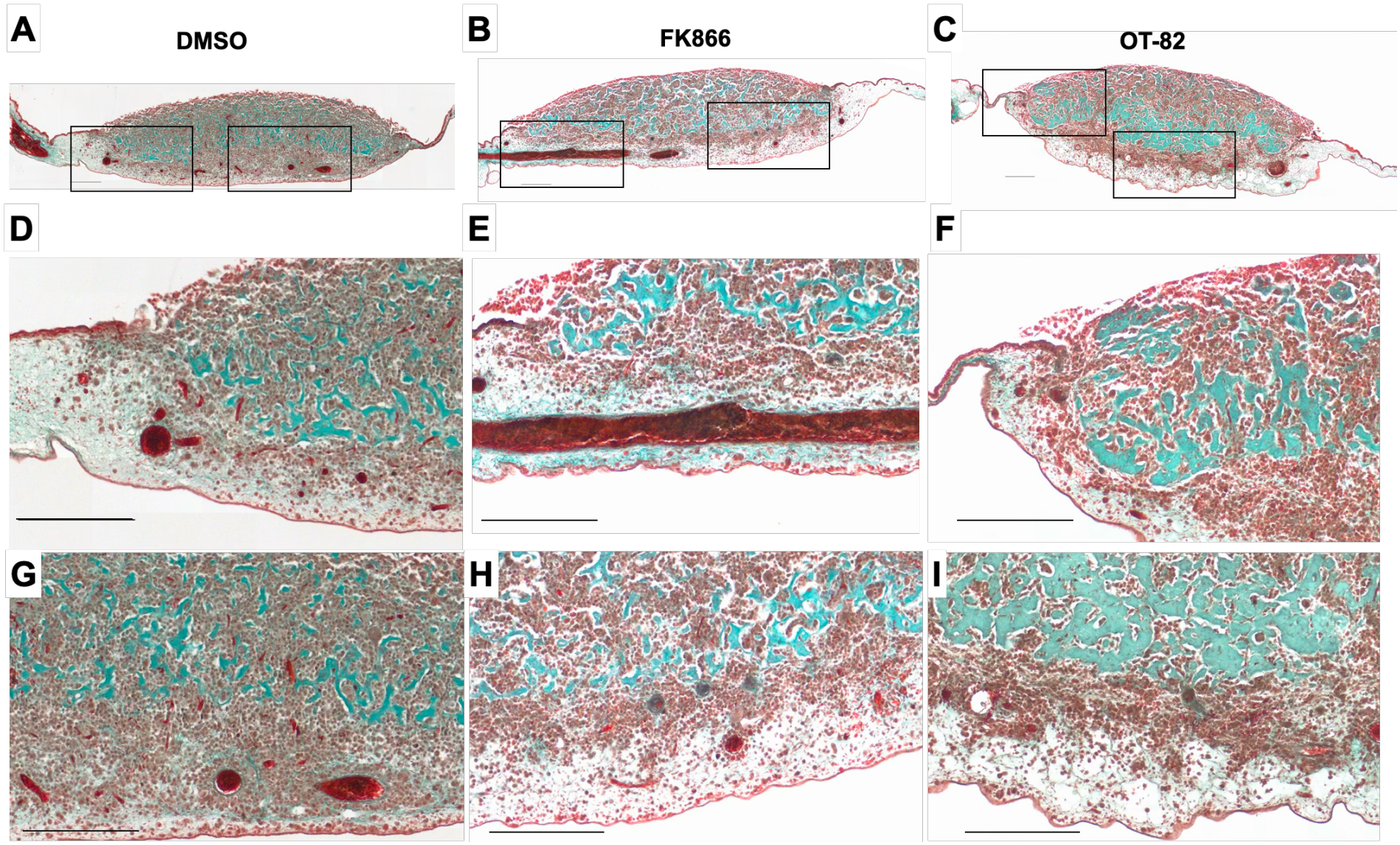
*In ovo* L-1236 xenografts. Tissue section of L-1236 lymphomas stained with Masson-Goldner trichrome. Extracellular collagen is green in color. DMSO controls (A,D,G) are compared to FK866-treated tumors (B,E,H) and to OT-82-treated tumors (C,F,I). The higher magnifications (G,H,I) show that invasion into the collagenous stroma is most efficiently blocked by OT-82. Bar = 300 µm.

**Suppl. TABLE 2:** Small molecule inhibitors.

| Inhibitors | Working concentration | Catalog-Nr | Manufacturer |
|---|---|---|---|
| FK866 | 0.5-50 nM | F8557 | Sigma-Aldrich, München, GER |
| OT-82 | 0.25-50 nM | HY-136241 | Hycultec, Beutelsbach, GER |
| zVAD fmk | 10 µM | S7023 | Selleckchem, Houston, USA |
| Bafilomycin A1 | 10 nM | S1413 | Selleckchem, Houston, USA |
| Sm-164 | 50 mM | S7089 | Selleckchem, Cologne, Germany |
| GNE-618 | 100 nM | HY12628 | Hycultec Beutelsbach Germany |
| KPT-9274 | 1 µM | S844 | Selleckchem, Cologne, Germany |
| NAMPT-IN-1 | 100 nM | HY12971 | Hycultec Beutelsbach Germany |
| GNE-140 | 2,5-50µM | S6675 | Selleckchem, Cologne, Germany |
| Oligomycin | 1.5 µM | O4876 | Sigma-Aldrich, München, GER |
| FCCP/ Carbonyl cyanide 4-(trifluoromethoxy)phenylhydrazone) | 0.5 µM | C2920 | Sigma-Aldrich, München, GER |
| Rotenone | 2 µM | 45656 | Sigma-Aldrich, München, GER |
| Antimycin A | 1 µM | A8674 | Sigma-Aldrich, München, GER |
| 2-DG | 50mM | D8375 | Sigma-Aldrich, München, GER |
| Glucose | 10mM | G7021 | Sigma-Aldrich, München, GER |
| Click.iT EdU prolife-ration assay (iFluor647) | 10 µM | ab222421 | Abcam, Milton,UK |
| Zombie Green assay | 1:1000 | 1076512 | Biolegend, San Diego, USA |
| Zombie NIR viability dye | 1:1000 | 423105 | Biolegend, San Diego (CA), USA |
| eBioscience™ Foxp3/Transcription Factor Staining Buffer Set |  | 00-5523-00 | Invitrogen by Thermo Fischer Scientific, Waltham (MA), US |

**Suppl. TABLE 3.**
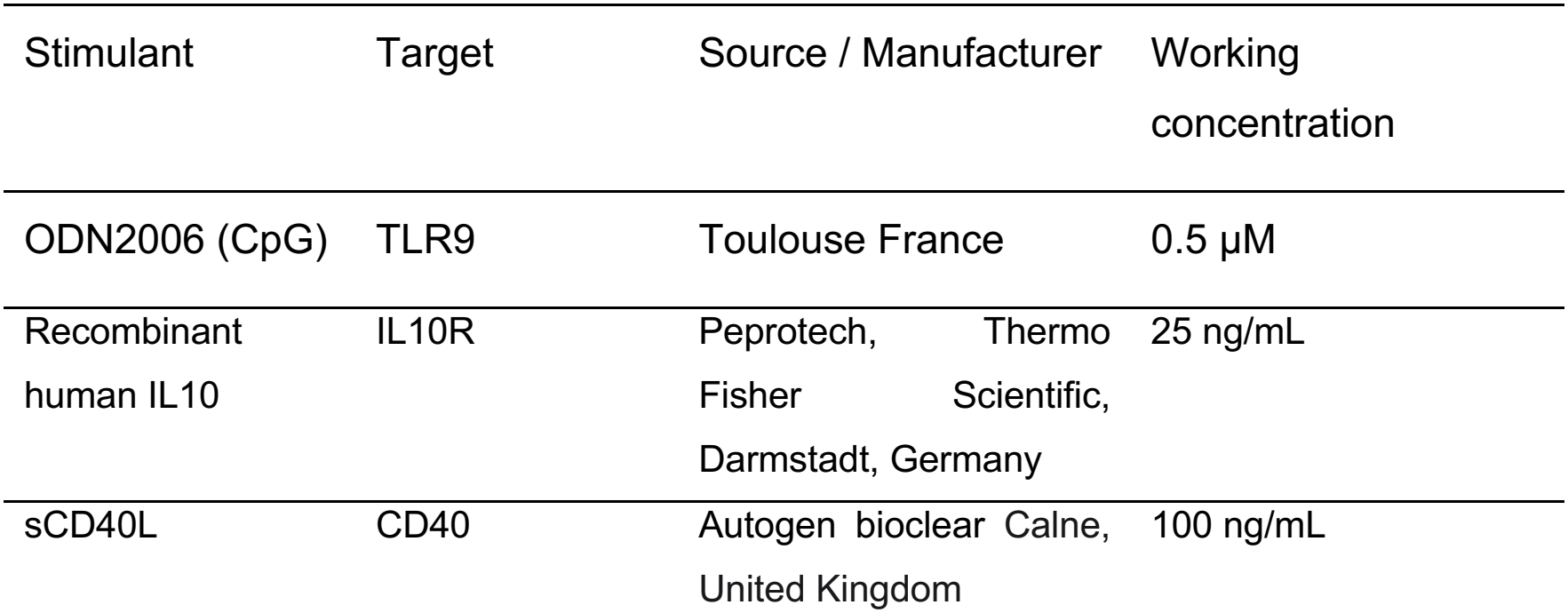
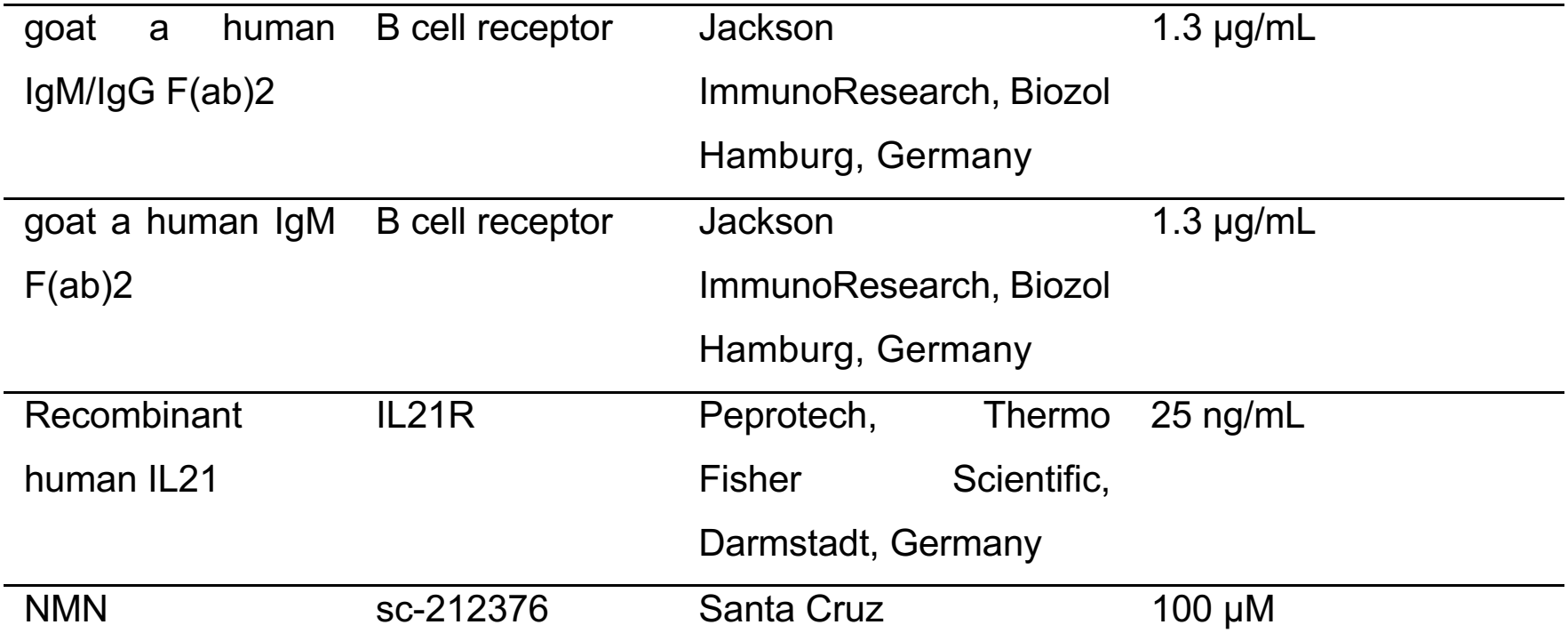
Stimulants.

| Stimulant | Target | Source / Manufacturer | Working concentration |
|---|---|---|---|
| ODN2006 (CpG) | TLR9 | Toulouse France | 0.5 µM |
| Recombinant human IL10 | IL10R | Peprotech, Thermo Fisher Scientific, Darmstadt, Germany | 25 ng/mL |
| sCD40L | CD40 | Autogen bioclear Calne, United Kingdom | 100 ng/mL |
| goat a human IgM/IgG F(ab)2 | B cell receptor | Jackson ImmunoResearch, Biozol Hamburg, Germany | 1.3 µg/mL |
| goat a human IgM F(ab)2 | B cell receptor | Jackson ImmunoResearch, Biozol Hamburg, Germany | 1.3 µg/mL |
| Recombinant human IL21 | IL21R | Peprotech, Thermo Fisher Scientific, Darmstadt, Germany | 25 ng/mL |
| NMN | sc-212376 | Santa Cruz | 100 µM |

**Suppl. TABLE 4.** Antibodies and reagents for Immunoblotting, SCENITH and BH-3 profiling.

| Antibodies | Order Number. | RRID | Clone-Nr. | Manufacturer | Dilution |
|---|---|---|---|---|---|
| Rabbit-α-Cleaved PARP (Asp214) | 5625 | AB_10699459 | D64E10 | Cell Signaling, USA | 1:1000 |
| α-Fas | 05-201 | AB_309653 | CH11 | Merck, Darmstadt, GER | 150 ng/ml |
| α-LC3 I-II | 4108 | AB_2137703 | - | Cell Signaling,USA | 1:1000 |
| α-MLKL | 183770 | AB_3751480 | - | Abcam, Milton, UK | 1:1000 |
| α-MLKL (phospho S358) | 187091 | AB_2619685 | EPR9514 | Abcam, Milton,UK | 1:1000 |
| Rabbit-α-NAMPT | 86634 | AB_2800084 | D7V5J | Cell Signaling, USA | 1:1000 |
| Mouse α-Tubulin | 05-829 | AB_310035 | DM1A | Millipore, Schwalbach, GER | 1:2000 |
| mouse-α-rabbit-IgG-HRP | sc-2357 | AB_628497 | - | SantaCruz Biotechnologie Heidelberg, GER | 1:20000 |
| Goat-α-mouse-IgG-HRP | sc-2005 | AB_3717730 | - | SantaCruz Biotechnologie Heidelberg, GER | 1:20000 |
| α-CD30 | M0751-01 | AB_2207608 | BER-H2 | Dako | 1:40 |
| α-CD15 | M363129-2 |  | Carb-3 | Dako | Ready to go |
| α-cytochrome c-AlexaFluor647 | 612310 | AB_2565241 | 6H2.B4 | Biolegend, San Diego, CA, USA | 1:400 |
| α-Puromycin – Alexa Fluor 488 | 381506 | AB_2927825 | 2A4 | Biolegend, San Diego (CA), USA | 1:10 |

### Cell culture and Isolation and stimulation of primary human B cells

All cell lines were cultured in RPMI 1640 (Anprotec, Bruckberg, Germany) supplemented with 2 mM glutamin, 10 % FCS (Anprotec, Bruckberg, Germany) and 1:100 penicillin/streptomycin (Thermo Fisher Scientific, Darmstadt, Germany) at 37 °C with 5 % CO_2_. To repress *MYC* in P493-6, the cells were treated with 1 ng/mL doxycycline for 24 h and subsequently stimulated as described before ^5^. For cell doubling experiments a hemocytometer and trypan blue staining was employed. NAMPT inhibitors FK866 (Sigma-Aldrich, München, GER) or OT-82 (Hycultec, Beutelsbach, Germany) were used as indicated in the result section.

Cell viability (metabolic activity) was also analysed using resazurin (Resazurin Cell Viability Assay, Canvax, Valladolid, Spain) as a fluorometric method that uses enzymatic reduction of resazurin to resorufin by viable cells, resulting in a color change that can be quantified. To determine the metabolic activity cells were incubated in a 384-well plate for the specified time period in the absence or presence of NAMPT inhibitors. Afterwards, to the cells 1/10 of the cell culture volume of resazurin was added and further cultured for 2h. Subsequently, the fluorescence of the newly formed resorufin was measured (λ_ex_ = 560 nm, λ_em_ = 590 nm).

The IC₅₀ values for OT-82 were determined using concentration-response curves based on enzymatic reduction of resazurin and cell doubling experiments by hemocytometer and trypan blue staining, employing a non-linear regression analysis using a four-parameter variable-slope model (inhibitor vs. response) in GraphPad Prism 11.1.0.

Human peripheral blood mononuclear cells (PBMCs) were isolated by Ficoll-Isopaque centrifugation from Buffy coats of healthy donors as described before ^66^. The analysis was approved by the UMG Ethics Committee (No.16/5/18An). Briefly, untouched B cells were isolated by magnetic separation using B cell isolation kit II in combination with LS columns (Miltenyi Biotec, Bergisch-Gladbach, Germany). Purity and viability of isolated cells was validated by flow cytometry on FACS Canto II (Becton Dickinson, Heidelberg Germany). For stimulation cells were seeded at the density of 1·10^6^ cells/ml. Cells were incubated with IL10 & CpG or activated by BCR crosslink for 24 hours.

### Flow cytometric analysis of cell cycle

The Zombie Green™ Fixable Viability Kit (BioLegend, San Diego, CA) was used according to manufacturer instruction. 5×10^5^ cells /mL were cutured in the presence of DMSO (ctrl), 50nM FK-866 or 25nM OT-82 for 24h. The pretreated cells were centrifuged (216 × g, 5 min), and the pellet (5 × 10⁵ cells) was resuspended in 200 µL of Zombie Green solution (1:1.000 in PBS). After 10 minutes of incubation in the dark, the samples were washed in 800 µl of PBS each, then resuspended in 350 µl of PBS and dispensed as technical triplets into 96-well plates (100 µl each). Next, 33 µl of a 4% PFA solution was added, and the samples were incubated in the dark for additional 10 minutes for fixation. Afterwards a neutralisation step was performed by adding 33 µl of N2 buffer was added to each well, and incubated again (10 min, dark, RT). Finally, 20 µl of Hoechst33342 (HB) (1:40 dilution in CyBC buffer) was added to each well. The cells were incubated overnight in the dark at 4 °C. The Zombie Green dye is used to distinguish living cells from dead cells. HB was used to visualize the cell cycle. Flow cytometry measurements were performed on the FACSCanto™ II or FACSFortessa™ and were conducted in a 96-well format as a high-throughput assay. Measurements for Zombie Green were taken at 515 nm in the FITC channel and at 460 nm for Hoechst in the HB channel (peak emission at 580 nm) of the BD FACSCanto™. This allows for the differentiation of preapoptotic cells.

For an additional, more detailed description of cell cycle changes we used a Click-iT EdU cell proliferation assays (Invitrogen/Thermo Fisher) which combines EdU (5-ethynyl 2’-deoxyuridine) labelling with click chemistry for detecting and quantitating newly synthesized DNA. The cells were treated with EdU (10 µM) and incubated for 30 min at 37 °C and 5% CO₂. in the presence of absence of inhibitors or stimulants as indicated in the main text/Figure legends. Fixation and permeabilization were performed using the Foxp3/Transcription Factor Staining Buffer Set according to the manufacturer’s instructions; the procedure involves four wash steps. EdU detection was performed after the first wash step: cells were treated with 500 µL of reaction mix per sample (TBS 438µl, CuSO_4_ (100 mM) 10 µl, iFluor 647 azide (500 µM) 2,5µl and EdU additive (=NaAscorbate) 50µl). This reaction mix was incubated for 30 minutes at room temperature. After the second wash step, in the combined protocol with SCENITH puromycin staining was performed according to the standard protocol. After two additional wash steps, Hoechst 33342 (1:40; 100 µL per sample) was added to the cells, which were then incubated for 30 minutes at room temperature. Finally, the cells were washed with PBS and pelleted by centrifugation (7 min, 100 × g, 20 °C),. Afterwards the stained and fixed cells were resuspended in MACS buffer, and analyzed by flow cytometry. Measurements for Hoechst 33342 were taken at 405 nm in the HoechstBlue channel (431/28), and for EdU at 637 nm in the AlexaFluor647 channel.

### Analysis of respiration and glycolytic capacities

HL cells were preincubated with FK866 or OT-82 for 24 h. Cells were washed and resuspended in XFA-medium. Analysing mitochondrial respiration by oxygen consumption (Mito Stress Test) cells were maintained in glutamine/glucose containing XFA medium. Analysing glycolysis by extracellular acidification (Glyco Stress Test) cells were maintained in glucose free XFA-medium. Cells were then added to the plates coated with shell limestone. Oxygen consumption rate (OCR) and extracellular acidification rates (ECAR) were measured by means of an XF Analyzer (Seahorse Bioscience, North Billerica, MA, USA) as described before (5). Before seeding, cell culture plates were coated with Cell Tak (Corning Inc., Corning, NY, USA) according to the manufacturer’s instructions. Metabolites and inhibitors were added to ports and measurements were performed. HL cells were preincubated with FK866 or OT-82 for 24 h. The next day, cells were counted and 1·10^5^ cells per well were seeded in XF Base medium (supplemented with1 mM pyruvate, 11 mM glucose and/or 2 mM glutamine) according to manufactures protocol for suspension cells. After attachment to the surface cells were incubated for 30 min at 37 °C without the addition of CO_2_ to equilibrate to measurement conditions. In the meantime corresponding inhibitors as indicated were prepared and loaded into the ports of a hydrated assay cartridge. Assay cartridge was calibrated, cell plate loaded into XFe analyzer and cycles were performed. From these data basal parameters as basal respiration, maximal respiration, ATP production spare respiratory capacity from OCR as well as basal ECAR and the Oligomycin response from ECAR were calculated according to manufactures protocol.

### Determination of the intracellular NAD(P)^+^ / NAD(P)H levels

|  |  |
|---|---|
| NAD<sup>+</sup> / NADH-Glo™ Assay | Promega, Madison, USA |
| NADP<sup>+</sup> / NADPH-Glo™ Assay | Promega, Madison, USA |

Both NAD^+^/NADH and NADP^+^/NADPH were measured individually using the appropriate NAD^+^/NADH-Glo™ or NADP^+^/NADPH-Glo™ assay according to the manufacturer’s recommendations. Luminescence was detected utilizing the SpectraMax (Molecular Devices, San Jose, California) for 500 ms. In brief, 1·10^6^ cells were harvested and resuspended in 1 mL phosphate buffered saline (PBS). To 50 µl of this cell suspension, 50 µL of dodecyltrimethylammonium bromide (1 % DTAB) in 0.2 M NaOH was then added. In a next step, this reaction mix was aliquoted in equal proportions (50 µl each) for separate measurement of NAD(P)^+^ and NAD(P)H. For the measurement of NAD(P)^+^, 25 µl HCl (0.4 M) was added to one aliquot. Both reaction solutions were incubated for 15 min at 60 °C and then additionally for 10 min at room temperature. For the measurement of NAD(P)^+^, 25 µl Trizma base was added, while 50 µl Trizma-HCl was added for the determination of NAD(P)H.

### Label-free NAD(P)H-fluorescence lifetime measurement (FLIM)

L-428 or L-1236 cells (1·10^5^ cells/mL) were exposed to DMSO in the same amount as used for inhibitors (ctrl), FK866 (50 nM), or OT-82 (25 nM) for 24 h in 6-well plates. NAD(P)H-FLIM imaging was then performed. Two-photon FLIM experiments were carried out on a specialized commercial laser scanning microscope (TriMScope II, LaVision Biotec, Miltenyi, Bielefeld, Germany) as previously described ^35,65^. A Ti:Sa laser (80 MHz, 140 fs pulses, Chameleon Ultra II, Coherent, Duisburg, Germany) tuned at 765 nm was used for NAD(P)H excitation ^65^. The images were recorded using the software Inspector Pro (LaVision Biotec/Miltenyi Biotech GmbH, Bergisch-Gladbach, Germany). The lifetime data were analyzed in phase domain using vector analysis, as described recently and using our custom-written Python algorithm (Version 3.9.7) ^35–37^.

### ParaHydrogen Induced Polarization (PHIP) NMR

The PHIP assay was used as described recently ^39^. Briefly, the [1-^13^C] pyruvate precursor was synthesized and hyperpolarized pyruvate was generated. In order to detect the ^13^C pyruvate signal, and the related lactate, the NMR signal was amplified several thousandfold using the protocol described earlier ^39^. The pyruvate-to-lactate conversion was monitored in real-time by following the ^13^C NMR fingerprints at 169 ppm (free [1-^13^C]pyruvate) and 182 ppm (free [1-^13^C]lactate) and applying a kinetic model (Khegai Model). Vinyl-*d_3_* 2-oxopropanoate-[1-^13^C]-3,3,3-*d_3_* (VP-*d_6_*) was synthesized according to literature (S. Glöggler, S. Korchak, A. P. Jagtap, P. Saul, D. Moll (Max-Planck-Gesellschaft zur Förderung der Wissenschaften e. V.), WO 2022/263619 A1, **2022)**.

PHIP experiments were performed as previously described using 10 mM of the catalyst ([1,4-bis(diphenylphosphino) butane](1,5-cyclooctadiene)rhodium(I) tetrafluoroborate) and 15 mM of VP-*d_6_* in 0.2 mL acetone-*d_6_*. Transfer of spin polarization from pH_2_-^1^H to the ^13^C moiety was done using the MINERVA pulse sequence ^67^.

The workup procedure was adapted with the following changes: addition of aqueous Na_2_CO_3_ (50 mM, 120 µL), followed by 2 s of N_2_ bubbling and 0.5 s of settling, evaporation in vacuo in a 65 °C water bath for 7 s in front of an approx. 400 mT magnet plate and filtration of the residual suspension through a syringe filter (Whatman Puradisc 13 mm GMF, pore size: 1.0 m, Thermo Fisher Scientific – Life Technologies GmbH) into a preloaded syringe with aqueous HEPES buffer solution (100 mM, 100 µL, pH = 3). ^13^C-spectra were recorded with a flip angle Θ of 18° and a repetition time of 3 s.

The final concentration of the hyperpolarized [1-^13^C]pyruvate in the cell suspension, was determined in phantom experiments and used for correcting the pyruvate concentration for the kinetic analysis (see below).

Kinetic Models and Data Analysis ^13^C spectra were processed using Bruker TopSpin 4.0.8 (Bruker Corporation, Billerica, Massachusetts, **2019**). Phase corrections in the 0th order, line broadening to 15 Hz and baseline corrections were applied. Kinetic analysis was performed and plotted using Matlab (*MATLAB*, *version 23.2.0.2365128 (R2023b)*, The MathWorks Inc., Natick, Massachusetts, **2023**). For the analysis of the kinetics of the pyruvate-to-lactate conversion, the two-way system, proposed by Khegai et al. was considered and adapted ^68^.

Signals of pyruvate (169 ppm) and lactate (182 ppm) were integrated for each 13C spectrum in the dataset, baseline corrected and the first ^13^C spectrum disregarded due to inconsistencies with the visualization of the calculated lactate data.

Integrals were normalized to the signal of highest intensity in the dataset, which corresponded to the first pyruvate integral in all cases. To estimate the pyruvate-to-lactate conversion of the injected hyperpolarized [1-^13^C]pyruvate, the rate constant *k*_PL_ was derived from the formulation of the two-way exchange model by Khegai et al. ^68^.

The accuracy of the calculated *k*_PL_ and *R*_eff_ values was tested by recalculating the lactate integrals using *k*_PL_ and *R*_eff_, the complete set of experimental pyruvate integrals, *Pyr*, and the experimentally determined lactate integral, *Lac*, from the starting point. As in some cases a deviation of the calculated integrals from the experimental integrals was observed, a small refinement of the model is proposed. Starting from different time points (j = 1, 2, 3, …, 5), the *k*_PL_ and *R*_eff_ values were calculated and their respective mean-squared error (MSE) over the complete dataset determined. This also takes into account data points that were neglected when calculating *k*_PL_ and *R*_eff_, making it more comparable. Calculations with the lowest MSE value were deemed best fitting and the respective *k*_PL_ and *R*_eff_ values used for further analysis.

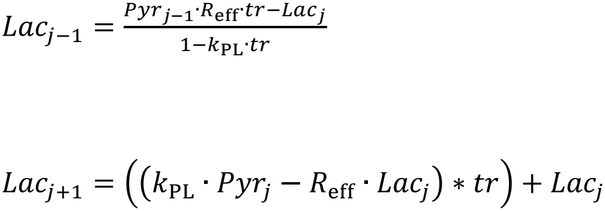

Where *Lac*_j-1_ is used for the calculation of all data points before the start point *j* and *Lac*_j+1_ for all data points after the start point.

For the comparison of different experiments, the flux *F* was calculated by normalizing the rate constant *k*_PL_ for the amount of pyruvate (*n*_Pyr_) and the number of cells (#Cells) used in the experiment.

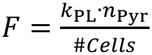

Statistical Analysis for PHIP

Statistical analysis of the flux values (*F*_PL_) was done using GraphPad Prism 10.2.2 (GraphPad Software Inc., Boston, Massachusetts, **2024)**. For the analyses of the control measurements (DMSO vs. DMSO + NMN) unpaired two-tailed t-tests, and for all other analyses unpaired one-tailed t-tests were performed. Gaussian distribution and identical standard deviations were assumed in all cases. ns -not significant, p > 0.05; *:p < 0.05; **: p ≤ 0.01; ***: p ≤ 0.001; ****: p ≤ 0.0001.

### Immunoblot and gene expression analysis

2·10^6^ cells/mL were washed (216 x g, 7 min, 4 °C) with ice-cold PBS twice and stored at -80 °C. Cell lysis was conducted by adding RIPA buffer (50 µL/2·10^6^ cells) supplemented with protease and phosphatase inhibitors, incubation on ice for 30 min, and ultrasound treatment (6 cycles, 10 sec on / 10 sec off, high intensity). After centrifugation (20800 x g, 15 min, 4 °C) supernatant was stored at -80 °C. Protein concentration was determined utilizing the Bradford assay. A corresponding amount of 4x loading buffer was added and samples were incubated for 5 min at 95 °C. 75 mm thick 10 % SDS Polyacrylamide gels were prepared in advance and stored at 4 °C for up to two weeks. Samples and molecular weight markers were loaded onto the gel after assembly of the gel chamber in the Running buffer. After adequate separation of proteins wet western blotting was performed utilizing equilibrated PVDF membranes (0.4 nm pores) for 1 h at 100 V and 4 °C. After confirming the successful transfer of proteins by ponceau staining, documentation and washing with TBS-T the membrane was blocked for 1 h in 5 % BSA TBS-T. Primary antibodies were incubated at 4 °C overnight. After three washing steps of 10 min with TBS-T respective HRP-coupled secondary antibodies were incubated for 1 h RT. Subsequently, three more washing steps were carried out and ECL solution for detection was added. Analysis was performed with ImageJ.

Differences in gene expression of NAMPT between P493-6^Mychigh^ and P493-6^Myclow^ cells were analyzed as described before ^11^. NAMPT primer sequences are purchased from MicroSynth Balgach, Switzerland. NAMPT for 5’-CTA CAG AGG AGT CTC TTC CCA AGA G-3’ and NAMPT_rev 5’-AAC AGA ATA GCC TGG AAC AGG ATC-3’.

### SCENITH (single-cell energetic metabolism by profiling translation inhibition)

SCENITH can be used for metabolic profiling by monitoring rapid changes in protein translation upon metabolic pathway inhibition ^40^. After the specified inhibition or stimulation period (see figure legend), the cells were seeded (10⁶ cells mL⁻¹, 500 µL well^-1^) and incubated with 2-deoxyglucose (100 mM), Oligomycin (1 µM) or a combination of both inhibitors (37 °C, 5 % CO₂, 15 min). The cells were then treated with puromycin (10 µg mL⁻¹) and incubated (37 °C, 5 % CO₂, 30 min). After the cells had been washed with cold PBS (7 min, 100 x g, 20 °C), they were stained with a fixable viability dye (1:1000 (100 µL sample^-1)^, 15 min, r.t.) (Zombie NIR (Biolegend, San Diego (CA), USA)) and washed with MACS buffer (7 min, 100 x g, 20 °C) and fixed (further informations can be found in the supplemental section). For fixation and permeabilisation, the Foxp3/Transcription Factor Staining Buffer Set was used according to the manufacturer’s instructions (eBioscience™ Foxp3/Transcription Factor Staining Buffer Set (Invitrogen by Thermo Fischer Scientific, Waltham (MA), USA)). Puromycin staining was carried out after two wash cycles with the permeabilization buffer (30 min, r.t.). After completing the manufacturer’s protocol the cells were resuspended in MACS buffer (Miltenyi Biotec, Bergisch-Gladbach, Germany) subjected to flow cytometry using a Fortessa flow cytometer (Becton-Dickinson, Heidelberg, Germany).

### Label-free, live-cell analysis for Metabolic profiling by exploiting NAD(P)H and FAD fluorescence via flow cytometry to define the optical redox ratio

For the flow cytometric measurement of NAD(P)H and FAD, the cells were washed twice with PBS (7 min, 100 x g, 20 °C) following 24-hour treatment with OT-82 or DMSO. NAD(P)H and FAD were then measured using their autofluorescence as described recently by Abir et al. (26). Parameters in flow cytometry using a Fortessa flow cytometer for NAD(P)H were: laser with 355nm excitation and filter BP431/28 to detect emission at 455nm and for FAD laser with 405nm excitation and filter BP525/20 for detecting emission at 530nm. The optical redox ratio was presented as MFINADH/MFIFAD. A decrease in this ratio indicates a more oxidized environment.

### BH3-profiling to characterize cytochrome c release

BH3-profiling was performed as described previously ^33^. Cells were incubated with 50 nM FK866 or 25 nM OT-82 24 h before BH3-profiling. Briefly, cells were permeabilized with digitonin and treated with a library of synthetic peptides. Peptides used were BIM, BAD, HRK, FS1 and MS1. Dimethyl sulfoxide was used as a negative control, whereas Alamethicin served as positive control. Cells were incubated with the peptides for 1 h at 25 °C and subsequently fixed with 4 % paraformaldehyde for 10 minutes. Finally, intracellular cytochrome c was stained with an immunofluorescence-labeled antibody and cells were subjected to flow cytometry using a Fortessa flow cytometer (Becton-Dickinson, Heidelberg, Germany).

### Transmission Electron Microscopy (TEM)

Specimens were fixed over-night with Karnovsky’s fixative containing 0.1 M sodium cacodylate buffer, washed in 0.1 M sodium cacodylate buffer for 10 min, transferred into osmium tetroxide solution and incubated for 2 h at 4 °C ^69^. Then, samples were rinsed with cacodylate buffer for 10 min and subsequently dehydrated in an ascending series of ethanol and processed as described previously ^70^. Embedding was performed in centrifugation tubes and cell pellets were centrifuged at 1000-4000 rpm after each step. Specimens were sectioned at 90 nm with Ultracut E microtome (Leica). Staining of sections was performed as described ^70^. Specimens were analyzed with Leo 906E TEM (Zeiss) (**FIGURE 3E-F, Suppl. FIGURE 4**). Electron microscopy of images in **FIGURE 4H** was performed using a JEM1011 transmission electron microscope (JEOL, Germany). Images were acquired at 1,000x, 2,500x and 25,000x magnification with a Gatan Orius SC1000A camera (Gatan GmbH, using the Digital Micrograph software package, United States).

### In ovo xenograft model of human HLs - Chick Chorioallantoic Membrane (CAM) Assay

Chicken eggs (Valo BioMedia GmbH, Osterholz-Scharmbeck, Germany) were incubated at 37.8 °C and 80 % humidity. For the *in ovo* assay, an approximately 0.75 cm² window was sawed into the egg shell at the third day of chicken embryo development. At day ten of chicken embryo development 2·10^6^ HL cells each embedded in 20 µl Matrigel (BD Bioscience, Franklin Lakes, USA) were inoculated onto the CAM. After 4 days of incubation on the CAM tumors were cut out, evaluated, photographed (Motic SMZ-161, Motic Asia, Hong Kong, China; camera: Moticam 3.0) and fixed in 4 % paraformaldehyde, 70 %EtOH and PTA. For histological and immunohistological analysis, tumors were embedded in paraffin and cut into 6 µm thick sections. Tumor areas were measured using the light microscopy photos and ImageJ software 1.45s (National Institutes of Health, Bethesda, USA). CAM tumors smaller than 0.1 cm^2^ were excluded and considered as non-successful tumor growth.

Conventional immunohistochemical staining of *in ovo* lymphomas with anti-CD15 or anti-CD30 was carried out according to standard procedures including endogen peroxidase blocking (10 min in methanol/H_2_O_2_) and antigen retrieval (20 min at 100 °C in 10 mM TE buffer, pH 9.0) prior to incubation with the antibodies. Detection was performed using the ZytoChemPlus (HRP) Polymer Bulk Kit (Zytomed Systems GmbH, Berlin, Germany). The counterstaining was performed with Haemalaun after Meyer (1:4) (Merck, Darmstadt, Germany) for 3-5 min and rinsing with water for 10 min ^69,70^. After dehydration, the sections were covered with the HistoKitII (Roth Germany).

Slides were scanned by a PathoZoomScan&LiveView Micorscopecamera (Olympus BX41 microscope).

### µCT scans of CAM tumors

In order to access tumor volume and blood content, specimens were stained with phosphotyngstic acid (PTA) according to the protocol described recently ^27,47,71^. Histological staining was performed with Masson-Goldner-Kit (Merck Millipore, Darmstadt, Germany). Slides were covered with Histokit II (Roth, Karlsruhe, Germany) and scanned by Patho Zoom Scan-Software (Leica, Wetzlar, Germany). Then they were embedded in 1 % agarose gel in 2-ml plastic tubes and scanned using the *in vivo* micro-CT (µCT) QuantumFX (Perkin Elmer) and the following acquisition parameters: 90 kV tube voltage, 200 µA tube current, FOV 20 x 20 mm^2^, 2 min total acquisition time resulting in 3D data sets with a voxel size of 40 x 40 x 40 µm^3^. The software Scry v6.0 was used for 3D rendering and volume measurement. For this purpose, the CAM around the tumor was manually removed using a virtual scalpel, and the tumor mass was segmented based on a brightness threshold.

### Statistical Analyses

Results are shown as mean or as mean ± standard deviation (mean ± SD) of the indicated number of samples. The statistical significance of the values was determined using Student’s t-test. If applicable group results were compared using the ANOVA-method (One-way or Two-way Analysis of Variance) with a subsequent Bonferroni’s post-hoc test to correct for multiple comparisons as indicated. Normal distribution and homogeneity of variance has been tested using the Kolmogorov–Smirnov Test and the F-test. For nonparametric group results, Kruskal-Wallis test with Dunn’s post-hoc test was performed. Significance levels are indicated as * p ≤ 0.05, ** p ≤ 0.01, *** p ≤ 0.001, **** p ≤ 0.0001. All statistical analyses and plots were done with GraphPad Prism 11.0.2 (GraphPad Software Inc., La Jolla, USA).

## Notes

### Competing Interest Statement

The authors have declared no competing interest.

